# Low-dimensional reasoning uses high-dimensional knowledge

**DOI:** 10.64898/2026.12.28.777088

**Authors:** Eva Berlot, Raphael Anstett, Floris P. de Lange

## Abstract

Our knowledge about the world is rich, and we can think about concepts along many different dimensions. How do we reason so flexibly and efficiently over this multidimensional knowledge? Cognitive map theories propose that we construct and navigate low-dimensional maps of dimensions needed for the task at hand. Most evidence, however, comes from intrinsically low-dimensional spaces learned from scratch. Here we investigated whether people also construct such low-dimensional maps from existing knowledge about everyday objects. In two preregistered experiments (N=113), participants compared objects, presented as words, along one or two task-relevant dimensions. Analyses on decision times showed that participants were able to reason over a spatial low-dimensional map. Yet, distance between words in high-dimensional semantic space also shaped decision times. Thus, task-specific maps do not replace the rich knowledge when reasoning about familiar concepts, challenging the view that reasoning is reduced to constructing and navigating low-dimensional task maps.

## Introduction

Over our lifetime, we acquire a vast amount of knowledge about the world. We can describe any everyday object along countless features, such as its size, colour, texture, taste, value, or emotional meaning. Yet, we somehow reason over this rich knowledge very flexibly and with little apparent effort. For instance, when packing a backpack for a weekend trip, we consider all sorts of factors: we weigh whether to take a thick sweater for cold nights or extra shoes in case of rain, and we might pick a cereal bar rather than a banana for a snack since it travels better. Such decisions seem trivial, yet they require us to reason over our high-dimensional knowledge spanning innumerable dimensions. How do we do this so efficiently?

One influential proposal to explain this is that we organize knowledge into cognitive maps.^1–3^ In these low-dimensional cognitive maps, concepts are thought to occupy points in space, with distances between concepts reflects their similarity. Reasoning then amounts to navigating between concepts on this map. This idea originally stems from work on spatial navigation,^4,5^ where place and grid cells found in the hippocampal-entorhinal system^6–8^ are postulated to form spatial maps of the environment that support flexible goal-directed behaviour, such as taking shortcuts.^4,5^ It has been argued that the same principle may extend beyond physical space to other types of cognition, and be a general mechanism for organizing knowledge.^2,3,9^ Evidence for this idea came from a seminal study,^10^ in which participants learned to associate locations in a two-dimensional abstract space (defined by bird leg and neck lengths) with Christmas symbols. When they mentally navigated this abstract space, grid-like signals were observed in some of the same brain regions that support spatial navigation. Since then, a growing body of work has found similar map-like coding for a range of non-spatial tasks.^11–16^ Cognitive maps may therefore be a general coding mechanism, originally evolved for spatial navigation, and since repurposed also for conceptual reasoning.^2,10^

However, nearly all the evidence stems from studies using spaces that are intrinsically low-dimensional and learned from scratch, often after extensive training. The observed low-dimensional representations may therefore not reflect a general tendency of the brain to compress knowledge into maps, but simply what these tasks ever require. In everyday life, by contrast, we mostly reason over concepts we already know, and that knowledge is typically anything but low-dimensional. Accordingly, semantic knowledge is typically modelled as a high-dimensional feature space in which each concept occupies a point, and concepts that share many features lie close to each other.^17,18^ This relational structure is well approximated by embeddings derived from word co-occurrence statistics, such as word2vec or GloVe, with distances between words tracking semantic similarity.^19–22^ Cognitive map accounts reconcile this richness of semantic knowledge with efficient reasoning by proposing that, for any given task, we ad-hoc construct low-dimensional maps from this high-dimensional space, spanning only the dimensions relevant to the task at hand.^3,9^ Yet, whether and how we actually compress our rich intrinsic knowledge onto such low-dimensional maps remains unknown.

In this study, we asked whether task demands can compress reasoning over high-dimensional conceptual knowledge onto a low-dimensional map and, if so, what form that map takes. To this aim, we designed a low-dimensional task on high-dimensional knowledge that people already possess, using words for everyday objects as stimuli.^23^ Participants performed a comparative judgment task on word pairs, and were explicitly instructed to consider only two dimensions of objects, namely their size and value, such that constructing a low-dimensional task representation would be fully sufficient to perform the task. We used response times as a window onto the representation people relied on, building on a well-established phenomenon that comparative judgments are faster the further apart items are on the compared dimension.^24,25^ For instance, people decide faster which item is larger when comparing a shoe and a boat, tor the similarly sized shoe and boot. For each pair of words, we computed how far apart the words were in the instructed task space and, separately, in the high-dimensional semantic space, derived from word embeddings,^26^ and related both to the observed response times.

To preface the results, we found that participants indeed constructed a spatial low-dimensional space of task-relevant dimensions over which they reasoned. At the same time, however, task-irrelevant semantic knowledge still influenced their response times. Both effects generalized to a second independent experiment on a one-dimensional comparison task. Thus, while we can construct low-dimensional cognitive maps for task-relevant features from intrinsic knowledge, high-dimensional knowledge still influences our decision processes.

## Results

### Low-dimensional reasoning on high-dimensional concepts

To examine whether people construct low-dimensional maps from intrinsic high-dimensional knowledge, we designed a task that required reasoning over everyday concepts in an explicitly instructed low-dimension space. Across both experiments, participants saw on every trial a pair of words, denoting everyday objects (**Fig. 1a**). The words were taken from the THINGSplus dataset,^23^ from which we selected 400 concrete, common, unambiguous object names (see Methods for details). In Experiment 1, participants were presented with a cover story framing their choice. They were told that they are housekeepers for a wealthy family moving overseas and have to decide which household items to send after the family. Their decision was to be based purely on the ratio of each item’s value relative to its size. Each word could therefore be positioned into a two-dimensional task space, defined by size and value of objects (**Fig. 1b**), which were obtained from ratings from the same THINGSplus database (see Methods for details).^23^ The correct choice was the word with the higher ‘bringability’ score (i.e. higher value to size ratio), which corresponds to the word’s position along the diagonal of the task space (see Methods for details). Trialwise feedback was provided to help with participants engagement and applying the correct two-dimensional task rule.

**Figure 1.**
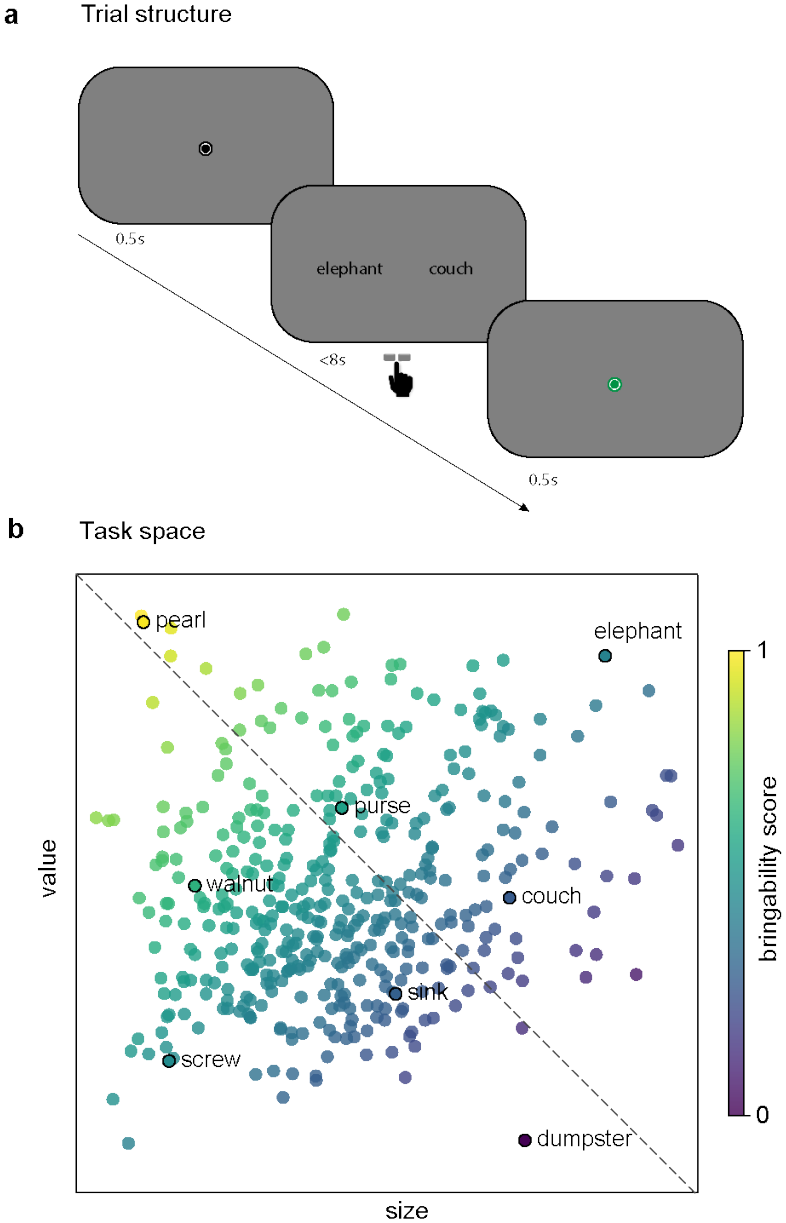
Task design for Experiment 1. **a,** Trial structure. Each trial began with a fixation dot (500 ms), followed by two words that remained on screen until participants responded (or a maximum of 8 seconds) by pressing the left or right button to choose the left or right word. Afterwards, fixation dot changed colour (for 500 ms) turning green for correct responses, red for incorrect responses, and blue in case no response was given in time. The trial structure was the same for Experiment 2. **b,** The two-dimensional task space for Experiment 1. Each dot represents one word, positioned by its normalized size and value ratings per word were obtained from the THINGSplus database.^23^ Dot colour indicates the bringability score for each word, from low (dark purple) to high (yellow) bringability scores. The dashed diagonal line indicates the bringability axis: each word’s score correspond to its projection onto this axis, increasing from bottom right to top left. Example words are labelled for illustration.

Participants (N=56) performed the task well above chance (mean accuracy = 69.8 ± 3.7%), with a mean response time (RT) of 1.72 ± 0.4 s (**Supplementary Fig. 1a**). Because accuracy reflects agreement with normative ratings rather than an objective ground truth, we used it primarily to confirm that participants followed the task. All subsequent analyses focused on RTs, which we modelled as a function of distances in the low-dimensional task space and the high-dimensional semantic space.

### Both low-dimensional and high-dimensional distances contribute to response times

We first investigated whether RTs depended on how far apart the two words in a trial were; either in the two-dimension (2D) task space, or in the high-dimensional (HD) semantic space. The 2D distance was measured as the Euclidean distance in the value-size task space, which reflects the length of a straight line between the two words on a two-dimensional map (**Fig. 2a**). The HD distance was measured as the cosine dissimilarity between high-dimensional word embeddings per word,^27^ because a word vector’s direction rather than length reflects its meaning.^28^ The distance between HD embeddings thus serves as a proxy for semantic similarity (see Methods for details). As a first, model-free test, we split trials into low- and high-distance pairs, separately for 2D and HD distance, and compared their mean RTs (**Fig. 2a-b**). Participants responded slower when the two words were close than far apart, for both the 2D distance (mean difference = 123.7 ms ± 95.0 ms, 95% CI of mean = [98.24, 149.14] ms; *t*(55) = 9.74, *P* = 1.42 × 10^-13^; Cohen’s *d* = 1.30), as well as HD distance (mean difference = 37.56 ms ± 68.7 ms, 95% CI of mean = [19.16, 55.95] ms; *t*(55) = 4.09, *P* = 1.42 × 10^-4^; Cohen’s *d* = 0.55). Thus, both 2D and HD distances influenced observe RTs.

**Figure 2.**
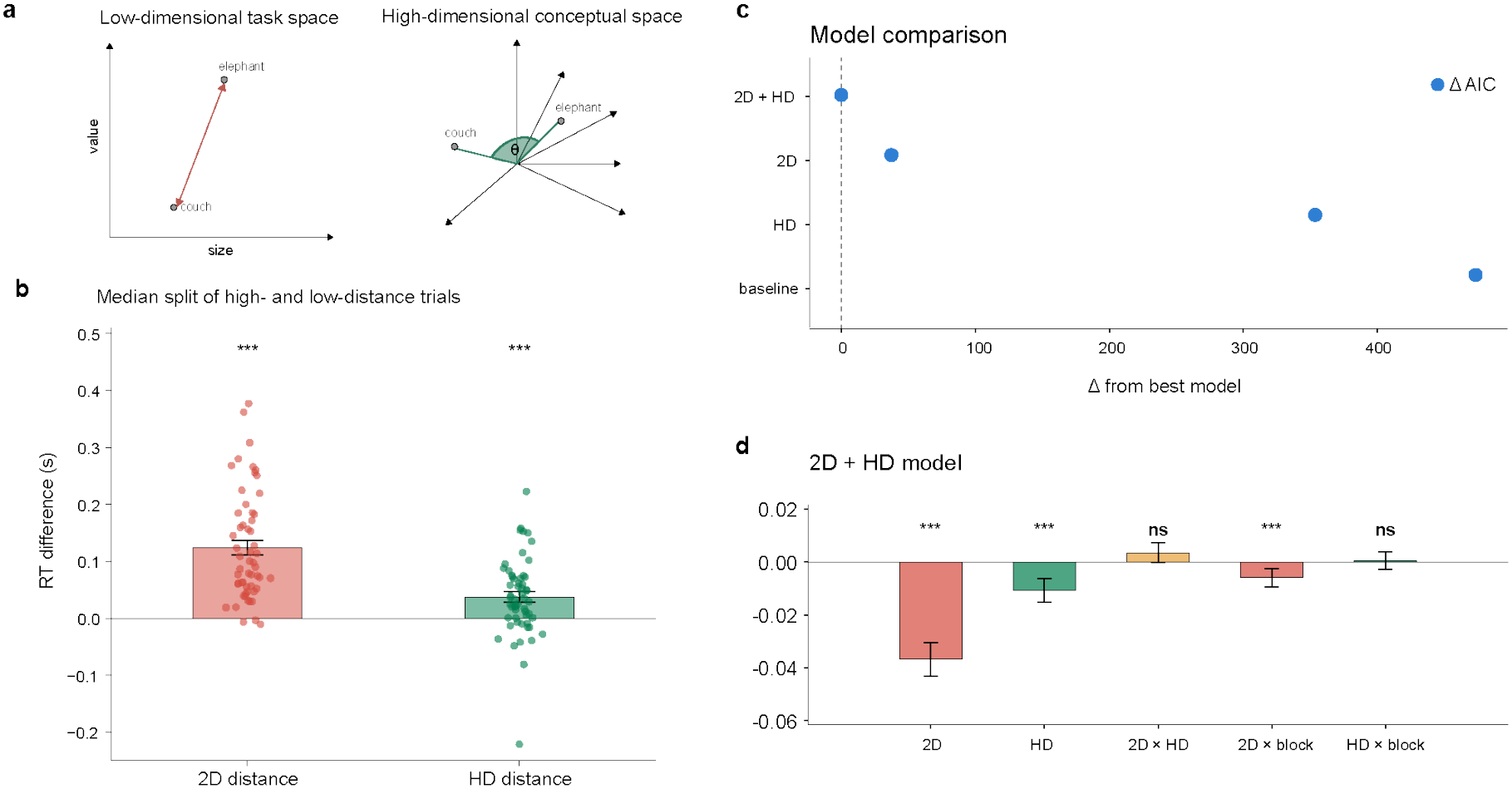
Contributions of low-dimensional and high-dimensional distances to account for response times (RTs) in Experiment 1. **a,** The two-dimensional (2D) distance is the Euclidean distance between words in the value-size task space. The high-dimensional (HD) distance is the cosine distance between words in the high-dimensional conceptual space, quantified with word co-occurrence embeddings.^27^ **b,** Mean RT difference between low- and high-distance trials (per-participant median split) for 2D and HD distance. Dots reflect individual participants and error bars show standard error of the group mean. **c,** Model comparison in terms of AIC difference scores between models from the best-fitting model accounting for trialwise RT: baseline model, models adding 2D or HD distance, or the combined 2D+HD model. The combined 2D+HD model accounts for the observed RTs best. **d,** Bars depicting fixed-effect estimates (*β*) from linear mixed-effects models predicting log-transformed reaction times; error bars show 95% confidence intervals. Negative estimates indicate faster responses. Both 2D and HD distances explained variance in RTs, but did not interact. The 2D distance strengthened over blocks, whereas the HD metric did not interact with block number. *** denotes *P* < 0.001 and ns denotes not significant (*P* > 0.05).

We next fit linear mixed-effects models to trialwise log-transformed RTs in order to assess the independent contributions of these different distance metrics. All models built on a ‘baseline’ model, which included experimental block (to account for general effects of time on task such as learning or fatigue), the length and frequency of both words per trial, random intercepts for participants and words, and by-participants random slopes for block (see Methods for details). In this baseline model, responses became faster across blocks, reflecting general learning, and were slower when the first word was longer (**Supplementary Fig. 2a**). We then extended the baseline model by building three other models on top of it, adding (1) a 2D-distance predictor, (2) an HD-distance predictor, or (3) both of them (2D+HD model). In each model, the distance predictors were entered together with their interaction with experimental block and by-participant random slopes for the distance predictors. The combined 2D + HD model also included an interaction between 2D and HD distances. The linear mixed effects models results showed that the combined 2D + HD model fit the data best (**Fig. 2c; Supplementary Table 1**). Specifically, adding the HD distance predictor to the 2D model improved the fit (likelihood-ratio test: χ^2^(4) = 45.34, *P* = 3.4 × 10^-9^; ΔAIC = 37.3, ΔBIC = 2.5), suggesting that the semantic HD distance separately accounts for variance in response times beyond the instructed task-relevant low-dimensional distance.

When inspecting parameters of the combined 2D+HD model (**Fig. 2d**), both 2D distance (β = −0.037, 95% CI [-0.043, −0.030], *t* = −11.33, *P* = 8.4 × 10^-18^) and HD distance (β = −0.011, 95% CI [−0.015, −0.006], *t* = −4.62, *P* = 1.3 × 10^-5^) had negative estimates. Participants thus responded faster on trials when the two words were further apart, be it in the low-dimensional task space or, independently, in the high-dimensional conceptual space. The interaction between two distance estimates did not reach significance (2D × HD: β = 0.0035, 95% CI [−0.0002, 0.0072], *t* = 1.84, *P* = 0.066). The 2D distance effect grew over the course of the experiment (2D × block: β = −0.0059, 95% CI [−0.0093, −0.0024], *t* = −3.36, *P* = 7.9 × 10^-4^), whereas the HD distance effect remained stable across blocks (HD × block: β = 0.00061, 95% CI [−0.00282, 0.00403], *t* = 0.35, *P* = 0.73). A similar pattern was observed for individual 2D and HD models (**Supplementary Fig. 2b-c**).

Together, these results suggests that participants constructed the low-dimensional task space which reflected the time it took them to make their decisions, and this influence grew over time with practice. In addition, decision times were shaped by the high-dimensional semantic relations between items, which remained stable throughout the experiment.

### The task space is represented as a two-dimensional map

We next examined in more detail what form the low-dimensional task representation takes. To do so, we compared a set of candidate low-dimensional metrics, each added to the baseline model (**Fig. 3a**; **Table 1**; see Methods for details).

**Figure 3.**
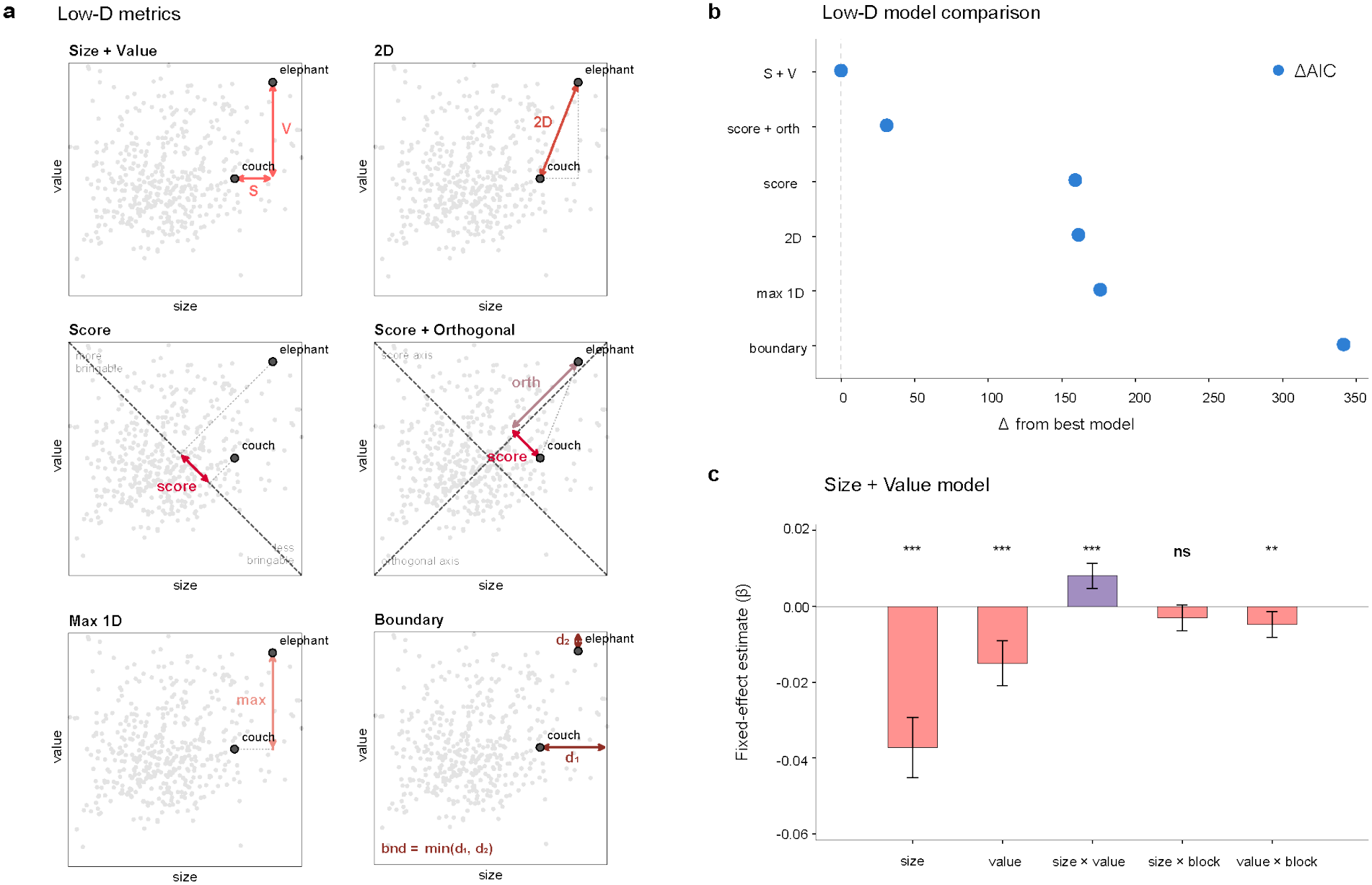
Low-dimensional models of the task space in Experiment 1. **a,** Different candidate low-dimensional metrics, illustrated for one word pair (couch and elephant). Size + Value (S+V) were included as two parameters capturing distance between two words for each of the instructed dimensions separately. The 2D distance was included as a single parameter, capturing the Euclidean distance between the two words in 2D-task space. Score (or bringability score) was included as a single parameter, reflecting the distance between two words on the diagonal projection, which determines each word’s bringability. In the score + orthogonal model, an additional parameter of the orthogonal distance was added to the score distance to capture the distance along the axis orthogonal to the score axis, capturing overall magnitude (e.g. both large and valuable vs. both small and non-valuable). Max 1D distance was determined per trial by comparing which of the two features (Size or Value) the two words differed more on. Boundary distance was calculated by taking the smaller of the two words’ distances to the nearest boundary of the task space. **b,** Model comparison in terms of AIC differences for all the low-dimensional models. The Size + Value distance model (S+V) best accounts for the observed RT data. **c,** Fixed-effect estimates from the winning low-dimensional Size + Value model predicting log-transformed reaction times (RTs). The two distances both uniquely contribute to explaining the variance in RTs, as well as interact with each other. Furthermore, the effect of value distance increased with time no task (block). Error bars show 95% confidence intervals. *** denotes *P* < 0.001, ** denotes *P* < 0.01, and ns denotes not significant (*P* > 0.05).

**Table 1.**
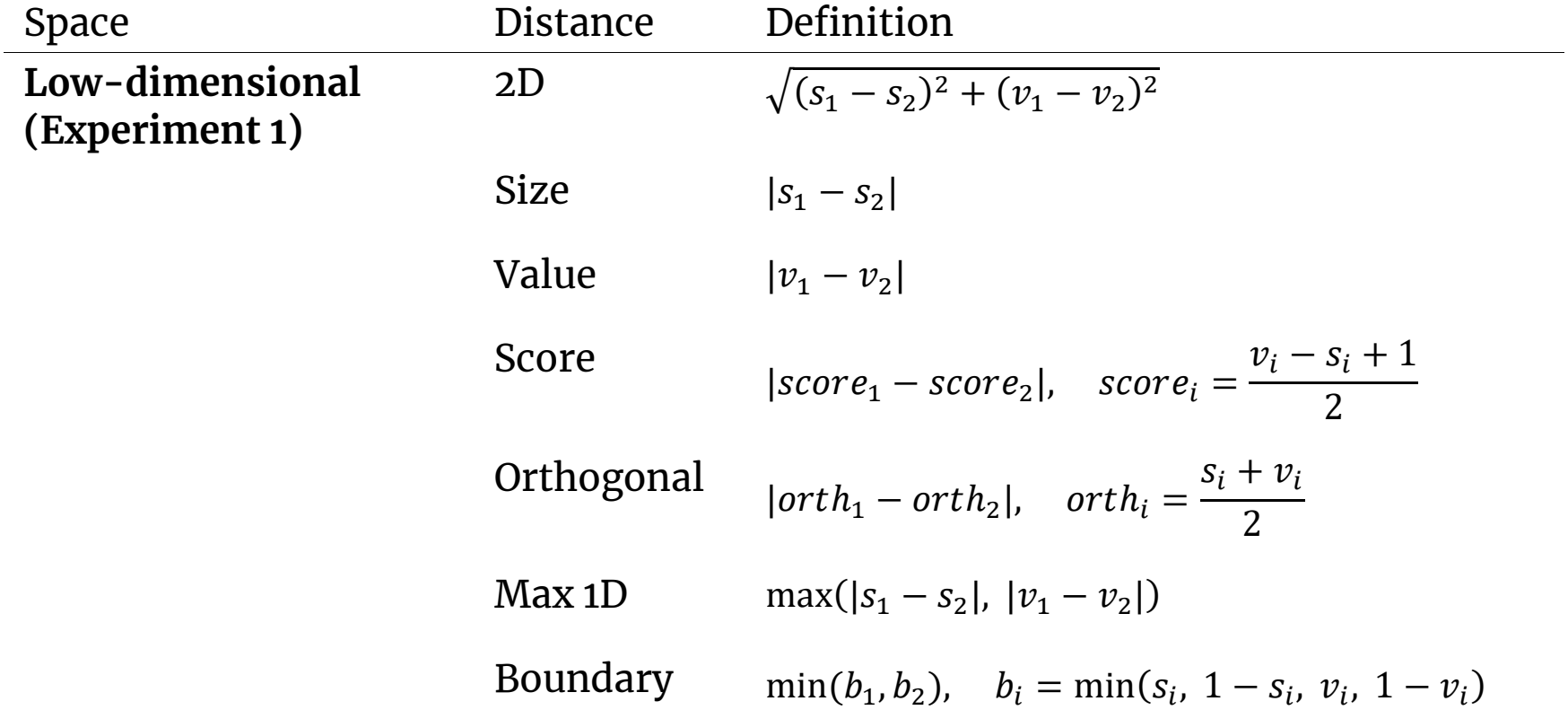
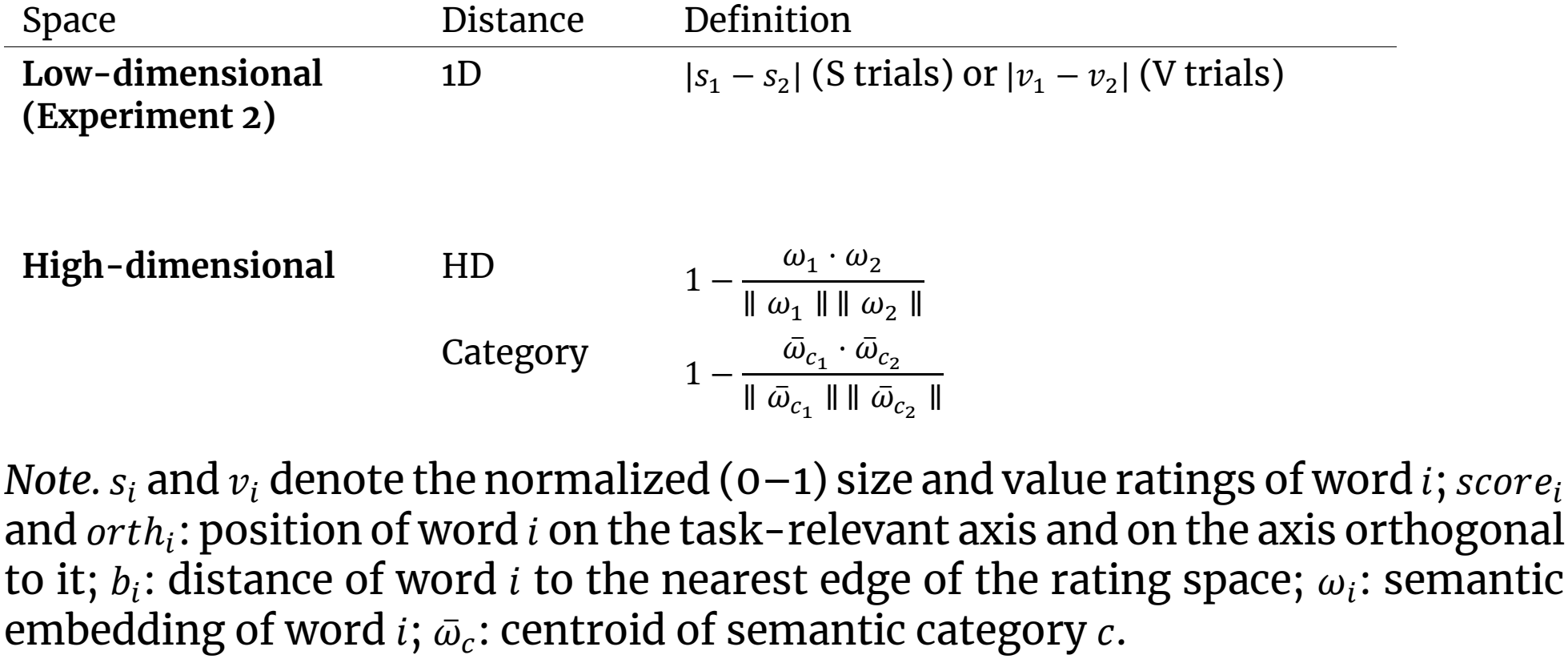
Overview of all distance predictors. All predictors are defined over the two words of a trial’s object pair, indexed by 1 and 2.

| Space | Distance | Definition |
|---|---|---|
| **Low-dimensional (Experiment 1)** | 2D | $\sqrt{(s_1 - s_2)^2 + (v_1 - v_2)^2}$ |
|  | Size | \|*s*<sub>1</sub> − *s*<sub>2</sub>\| |
|  | Value | \|*v*<sub>1</sub> − *v*<sub>2</sub>\| |
|  | Score | \|*score*<sub>1</sub> − *score*<sub>2</sub>\|, $score_i = \frac{v_i - s_i + 1}{2}$ |
|  | Orthogonal | \|*orth*<sub>1</sub> − *orth*<sub>2</sub>\|, $orth_i = \frac{s_i + v_i}{2}$ |
|  | Max 1D | max(\|*s*<sub>1</sub> − *s*<sub>2</sub>\|, \|*v*<sub>1</sub> − *v*<sub>2</sub>\|) |
|  | Boundary | min(*b*<sub>1</sub>, *b*<sub>2</sub>), *b*<sub>*i*</sub> = min(*s*<sub>*i*</sub>, 1 − *s*<sub>*i*</sub>, *v*<sub>*i*</sub>, 1 − *v*<sub>*i*</sub>) |
| Space | Distance | Definition |
| **Low-dimensional (Experiment 2)** | 1D | \|*s*<sub>1</sub> − *s*<sub>2</sub>\| (S trials) or \|*v*<sub>1</sub> − *v*<sub>2</sub>\| (V trials) |
| **High-dimensional** | HD | $1 - \frac{\omega_1 \cdot \omega_2}{\lVert \omega_1 \rVert \lVert \omega_2 \rVert}$ |
|  | Category | $1 - \frac{\bar{\omega}_{c_1} \cdot \bar{\omega}_{c_2}}{\lVert \bar{\omega}_{c_1} \rVert \lVert \bar{\omega}_{c_2} \rVert}$ |

*Note.* *s*<sub>*i*</sub> and *v*<sub>*i*</sub> denote the normalized (0–1) size and value ratings of word *i*; *score*<sub>*i*</sub> and *orth*<sub>*i*</sub>: position of word *i* on the task-relevant axis and on the axis orthogonal to it; *b*<sub>*i*</sub>: distance of word *i* to the nearest edge of the rating space; *ω*<sub>*i*</sub>: semantic embedding of word *i*; *ω̄*<sub>*c*</sub>: centroid of semantic category *c*.

First, we tested the most compressed task-relevant metric: the distance between the words in the bringability score, which corresponds to the distance between words’ projections onto the diagonal bringability score axis (see **Fig. 1b**). This metric is what participants were instructed to choose the words based on and received trialwise feedback for. This score distance indeed predicted observed RTs (β = −0.039, 95% CI [−0.045, −0.034], *t* = −13.74, *P* = 7.5 × 10^-22^), with larger score distances corresponding to faster responses. The influence of score distance grew over blocks (β = −0.011, 95% CI [−0.014, −0.008], *t* = −6.40, *P* = 1.6 × 10^-10^; **Supplementary Fig. 3c**). Next we compared a model where we added a distance metric to brigability score along the orthogonal distance (**Fig. 3a**), which was irrelevant to the decision but captures the two-dimensional task space. This model outperformed that with bringability score alone (χ²(4) = 136.07, *P* = 2.0 × 10^-28^; ΔAIC = 128.1, ΔBIC = 93.2), demonstrating that a two-dimensional model better captures performance than just the task-relevant score distance metric.

Next, we asked whether this two-dimensional space is better described along the originally instructed dimensions, by entering size and value distances as two separate predictors. This size + value model accounted best for RTs amongst all the low-dimensional models, under both AIC and BIC (**Fig. 3b; Supplementary Table 1**). Notably, it also outperformed the score + orthogonal model (ΔAIC = 31.0, ΔBIC = 31.0), although both span the same two-dimensional space with the same number of parameters and differ only in the orientation of their axes. Thus, participants relied on a two-dimensional task space representation with the originally instructed dimensions as the axes.

When examining model parameters for the winning size + value model (**Fig. 3c**), we saw that RTs were faster for larger size distances (β = −0.037, 95% CI [−0.045, −0.029], *t* = −9.18, *P* = 3.3 × 10^-13^) and, independently, for larger value distances (β = −0.015, 95% CI [−0.021, −0.009], *t* = −4.98, *P* = 4.7 × 10^-6^). The two distances interacted positively (β = 0.0080, 95% CI [0.0047, 0.0114], *t* = 4.71, *P* = 2.4 × 10^-6^), indicating that the two dimensions were integrated together: the effect on RTs was attenuated for word pairs that were far apart on both dimensions. Participants thus considered and integrated both of the instructed dimensions into a map-like representation rather than just relying on them independently. The effect of value distance strengthened over the course of the experiment (β = −0.0048, 95% CI [−0.0081, −0.0014], *t* = −2.77, *P* = 0.0056), whereas the effect of size distance did not change significantly (β = −0.0030, 95% CI [−0.0064, 0.0003], *t* = −1.77, *P* = 0.077).

We also tested two simpler heuristics that participants could have relied on instead of a full two-dimensional spatial representation. The first metric (max 1D) assumes that participants compared the words only on the dimension along which they differ more, which could be size on some trials and value on others. The second metric (boundary) assumes that decisions are faster when either word lies close to the edge of the task space, where its size or value is extreme. Both of these models accounted for RTs considerably worse than the size + value model (max 1D: ΔAIC = 176.0, ΔBIC = 141.2; boundary: ΔAIC = 341.3, ΔBIC = 306.5; **Fig. 3b; Supplementary Table 1**). Furthermore, the model with the size and value dimensions also outperformed the previously tested single 2D distance metric (ΔAIC = 124.0, ΔBIC = 124.0). Altogether, this demonstrates that participants did not reduce the task to a one-dimensional decision variable nor relied on simple heuristics. Instead, they reasoned over a two-dimensional task space, best described along the instructed dimensions of size and value.

### Semantic categories shape reasoning and modulate the task map

Having established that the task-relevant component of reasoning relies on a two-dimensional spatial task map, we turned to the task-irrelevant high-dimensional contribution of semantic knowledge. We previously observed that the distance between words in the high-dimensional semantic space (HD) explained additional variance in RTs over and beyond 2D task distance (**Fig. 2c-d**). We next asked whether this effect of high-dimensional conceptual knowledge may be even better captured by a coarser semantic structure, such as category membership, rather than the precise position of each word in the semantic high-dimensional space. To examine this possibility, we performed hierarchical clustering on the word embeddings, which yielded eight semantic categories on our object words (**Fig. 4a**; see Methods for details). These categories were reliably structured and clearly separated from each other in the high-dimensional space (silhouette coefficient = 0.11; permutation test *P* value <0.0002; **Fig. 4a**), but did not systematically cluster in the task space (silhouette coefficient = -0.14; *P* = 0.98; **Fig. 4b**). Category membership therefore carried no information about the task-relevant dimensions that could have helped with participants perform the task.

**Figure 4.**
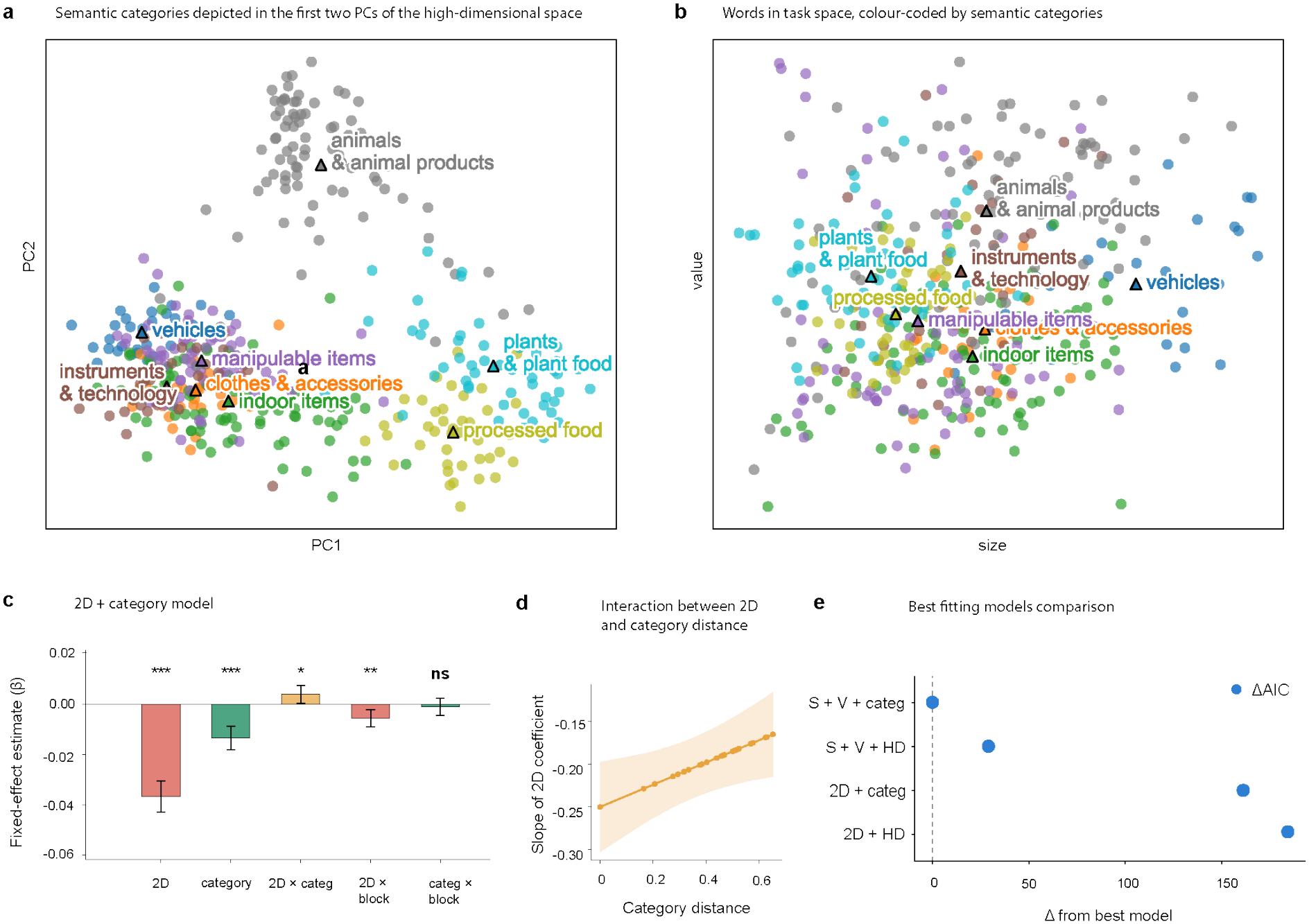
Semantic categories and their contribution to response times in Experiment 1. **a,** Words projected onto the first two principal components of the high-dimensional embedding space, coloured by the eight semantic categories obtained from hierarchical clustering. Centroids are displayed as triangles with the respective category label next to them. **b,** Same object words in the task space, coloured by semantic categories with triangles marking category means. Semantic categories did not systematically cluster in the task space. **c,** Fixed-effect estimates of the 2D + category (categ) model, predicting log-transformed reaction times (RTs) in Experiment 1. Larger distances between words in the 2D space, or between the corresponding HD category centroid predicted faster RTs. Furthermore, the 2D and semantic category distances interacted with each other. Error bars show 95% confidence intervals. *** denotes *P* < 0.001, ** denotes *P* < 0.01, * denotes *P* < 0.05, and ns denotes not significant (*P* > 0.05). **d,** Effect of 2D distance as a function of category distance (i.e. the 2D x category interaction). The closer the semantic category centroids, the more RTs were explained by the 2D distance between words, with 2D effect being the strongest for the same category words (category distance = 0). Shaded error bar reflects the standard error of the 2D coefficients. **e,** Comparison of models containing both low-dimensional and high-dimensional distance metrics best accounting for RTs in Experiment 1. The size + value + category model overall best explained the observed RTs.

To test whether category membership nonetheless influenced participants’ decisions, we computed for each trial a category distance, defined as the cosine distance between the centroids of the two words’ categories in the high-dimensional semantic space. As an example, for the pair ‘couch’ and ‘elephant’, we took the distance between the centroids of ‘animals’ and ‘indoor items’ rather than the pairwise distance between the words themselves (which was the HD distance definition). We then combined the category distance with 2D distance in a single model, replacing the item-wise HD distance we used previously (**Fig. 2b-c**). RTs were faster for larger 2D distance (β = −0.037, 95% CI [−0.043, −0.030], *t* = −11.39, *P* = 1.2 × 10^-17^), and, independently, for larger category distance (β = −0.013, 95% CI [−0.018, −0.009], *t* = −5.63, *P* = 3.1 × 10^-7^) (**Fig. 4c**). Moreover, the category distance interacted with 2D distance (β = 0.0041, 95% CI [0.0005, 0.0076], *t* = 2.26, *P* = 0.024), indicating that the effect of 2D-distance is strongest when words come from the same category (e.g. comparison of two animals), and weakens as the distance between their respetive categories increases (**Fig. 4d**). Similarly as before, we observed the interaction of 2D effect with experimental block (β = −0.0054, 95% CI [−0.0088, −0.0020], *t* = −3.14, *P* = 0.0017), whereas the effect of category distance remained stable throughout the experiment (β = −0.00097, 95% CI [−0.00437, 0.00243], *t* = −0.56, *P* = 0.58).

Finally, we combined the best low- and high-dimensional metrics to identify the overall best model to account for the observed RTs. Altogether, the model combining size, value and category distances fit the observed RT data the best, under both AIC and BIC (**Fig. 4e**; see **Supplementary Fig. 4** for model parameters; see **Supplementary Table 1** for all model comparisons). Adding category distance improved the fit of the size + value model (χ²(5) = 70.37, *P* = 8.6 × 10^-14^; ΔAIC = 60.4, ΔBIC = 16.8), and category distance again outperformed the item-wise HD distance (ΔAIC = 29.1, ΔBIC = 29.1).

In sum, reasoning in Experiment 1 jointly relied on a two-dimensional task map and coarser semantic knowledge about the items. Importantly, even though semantic categories carried no information about the task space, they shaped how the task-related map was used, with decisions more influenced by task space when the items belonged to the same or nearby categories.

### Generalization to one-dimensional reasoning

To validate and extend our findings, we ran a second preregistered experiment in an independent sample of participants (N=57; see Methods for details). One possible concern from Experiment 1 was that the framining of the cover story about packing household objects may have encouraged participants to consider other dimensions beyond size and value, which may be relevant when moving (e.g. usefulness or emotional value of items), despite explicit instructions and feedback on the two-dimensional rule. To exclude this possibility, Experiment 2 used the same word stimuli but no cover story. In addition, we reduced the task space from two dimensions to a single dimension: participants had to judge which of the two words was larger or which one was more valuable, in separate halves of the experiment, with the order counterbalanced across participants. This allowed us to test whether the joint contribution of task-relevant and high-dimensional semantic distances extends even to a one-dimensional comparison task. Here, the task-relevant distance is the difference between the words on the judged dimension (i.e. size or value, referred to as 1D distance). Note that the same size and value ratings were used as in Experiment 1.

Participants performed well above chance on each dimension (**Supplementary Fig. 1b-c**): for judgments on size (accuracy = 88.85% ± 4.95%, RT = 1.55 ± 0.34 s), as well as on value of pairs of objects (accuracy = 69.74% ± 4.82%, RT = 1.60 ± 0.39 s).

Next, we split the trials per dimension into low- and high-distance trials (for 1D and HD distances separately). The results replicated what we observed in Experiment 1 for both of the judged dimensions: participants responded more slowly when the two words were close to each other than far apart (**Fig. 5a-b**). This was the case for both 1D distance (size: mean difference = 224.56 ± 105.91 ms, 95% CI [196.46, 252.66] ms, *t*(56) = 16.00, *P* = 1.48 × 10^-22^, Cohen’s *d* = 2.12; value: mean difference = 126.23 ± 92.68 ms, 95% CI [101.64, 150.82] ms, *t*(56) = 10.28, *P* = 1.65 × 10^-14^, Cohen’s *d* = 1.36), as well as HD distance (size: mean difference = 21 ± 55.63 ms, 95% CI [6.79, 36.32] ms, *t*(56) = 2.92, *P* = 4.98 × 10^-3^, Cohen’s *d* = 0.39; value: mean difference = 49.72 ± 78.69 ms, 95% CI [28.84, 70.60] ms, *t*(56) = 4.77, *P* = 1.35 × 10^-5^, Cohen’s *d* = 0.632). Thus, even when asked to only judge two words only on a single dimension, the high-dimensional distance still influences RTs.

**Figure 5.**
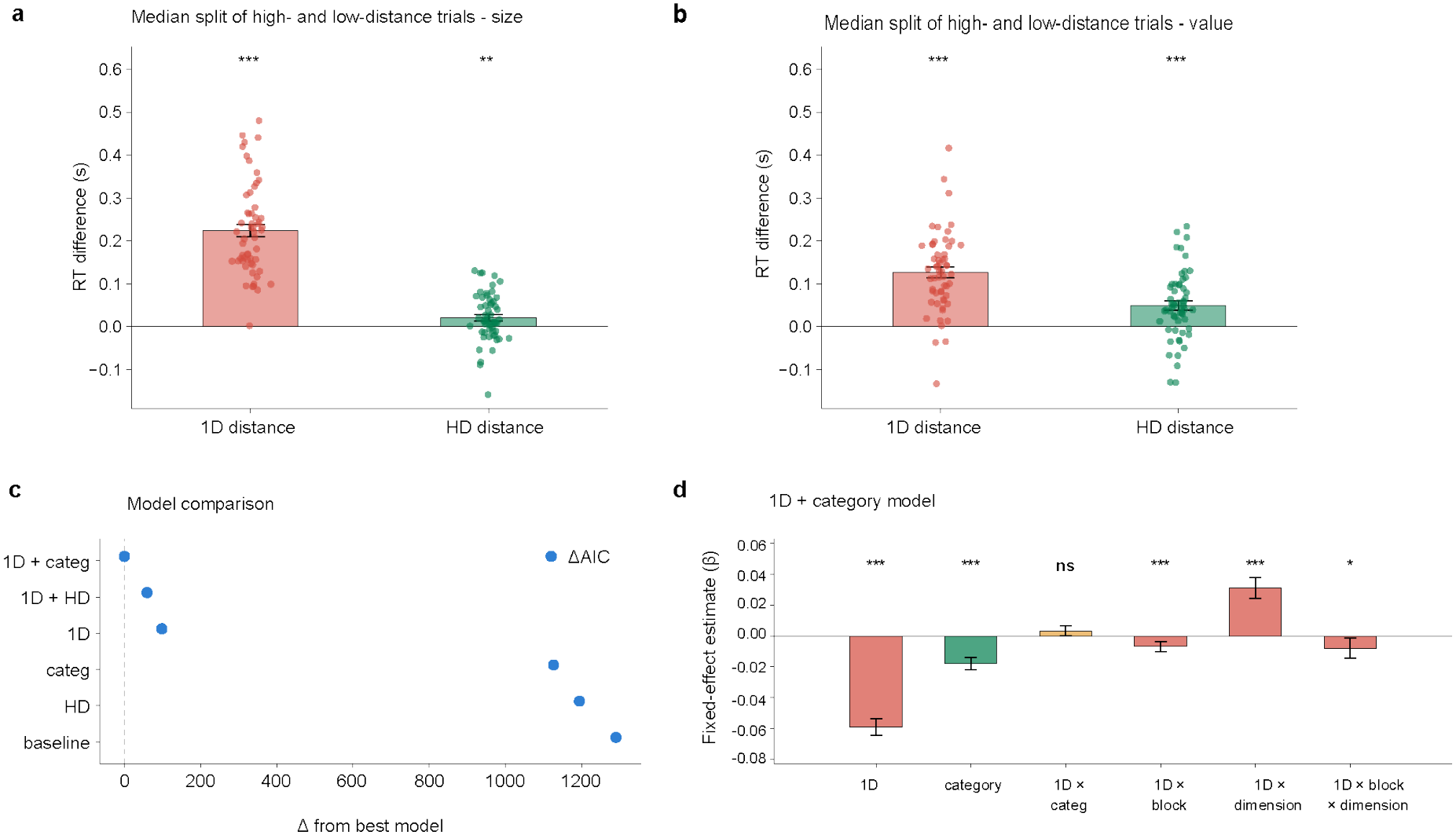
Task performance and linear mixed effect model comparison accounting for reaction times (RTs) in Experiment 2. **a,b,** Mean reaction time (RT) difference between low- and high-distance trials (from median split) for the ‘size’ **(a)** and ‘value’ **(b)** comparisons. The one-dimensional (1D) distance was measured as the difference in the size rating between the two words on a given trial. The high-dimensional (HD) distance was calculated in the same way as for Experiment 1, using the word co-occurrence embeddings.^27^ **c,** Model comparison explaining the log-transformed RTs, with a baseline model, high-dimensional (HD) distance metric, the semantic category high-dimensional (categ) metric, the 1D task-relevant metric and models combining the 1D distance with either high-dimensional semantic distance. The 1D + category model accounted for the data best. **d,** Fixed effect parameters for the winning model of 1D + category. Larger distances between words on the 1D task feature and between the corresponding HD category centroids predicted faster RTs. Error bars show 95% confidence intervals. *** denotes *P* < 0.001, ** denotes *P* < 0.01, * denotes *P* < 0.05, ns denotes not significant (*P* > 0.05).

Next, we fit, as in Experiment 1, linear mixed-effects model to assess the independent contribution of HD semantic distance and 1D task-relevant distance to the observed log-transformed response times. The baseline model here additionally included the judged dimension and its interaction with experimental block (see Methods for details; **Supplementary Fig. 5a**). On top of this baseline model, we compared models adding the 1D distance, item-wise HD distance, or category distance, as well as combinations of 1D with either of the two high-dimensional metrics. Note that the high-dimensional distances here are identical to those in Experiment 1, computed from trialwise distances in high-dimensional word embedding space, or the coarser categorical centroids. As in Experiment 1, the model combining the task-relevant low-dimensional distance (now 1D) with category distance best accounted for the observed response times, under both AIC and BIC (**Fig. 5c**; **Supplementary Table 2**; see parameters for single model estimates in **Supplementary Fig. 5**). Adding the category distance to the task-relevant 1D model significantly improved the model fit (χ²(3) = 104.37, P = 1.8 × 10^-22^; ΔAIC = 98.4, ΔBIC = 72.2). Furthermore, just as in Experiment 1, category distance also outperformed the itemwise HD distance (comparison of HD+1D vs. category + 1D model: ΔAIC = 59.6, ΔBIC = 59.6).

When inspecting the model parameters for the winning 1D + category model (**Fig. 5d**), a similar pattern as for Experiment 1 was observed. RTs were faster for larger 1D distances (β = −0.059, 95% CI [−0.064, −0.054], *t* = −21.20, *P* = 3.4 × 10^-31^) and, independently, for larger category distances (β = −0.018, 95% CI [−0.022, −0.014], *t* = −8.51, *P* = 8.4 × 10^-13^). The interaction between the two distance metrics was in the same direction as in Experiment 1, but just marginally significant (β = 0.0033, 95% CI [−0.0000, 0.0067], *t* = 1.96, *P* = 0.051). The effect of 1D distance strengthened over the course of the experiment (β = −0.0069, 95% CI [−0.0101, −0.0037], *t* = −4.22, *P* = 2.4 × 10^-5^). It was weaker for value than for size judgements (β = 0.031, 95% CI [0.024, 0.038], *t* = 8.81, *P* = 1.3 × 10^-18^), and its increase over blocks was more pronounced for value (1D × block × dimension: β = −0.0079, 95% CI [−0.0143, −0.0015], *t* = −2.42, *P* = 0.016).

Thus, in summary, across both experiments, observed RTs depended jointly on a low-dimensional representation from the two instructed dimensions, together with a coarser semantic category structure, even though the latter was irrelevant to the decisions.

## Discussion

Cognitive map theories propose that we construct low-dimensional spaces based on task demands, which span the dimensions we need for the task at hand.^2,3,9^ Most evidence for cognitive maps, however, comes from paradigms that are intrinsically low-dimensional and in which people have to learn new cognitive spaces from scratch. Here we investigated whether this principle also applies to the rich, high-dimensional semantic knowledge we already possess; in other words, whether we construct such map-like representations from intrinsic knowledge. Across two preregistered experiments, participants performed comparative judgments on pairs of words along an instructed set of two dimensions (or a single dimension). In both experiments, we observed that participants’ response times reflected the distances in the instructed task space, supporting the idea that we can form map-like structures from intrinsic knowledge for the task at hand. In addition, however, response times were still also influenced by task-irrelevant distances between words in a high-dimensional semantic space. Thus, while we can construct map-like structures in task spaces, the reasoning process appears to consider more dimensions, with irrelevant conceptual knowledge leaking into the decision processes.

Our results demonstrate that participants formed and reasoned over a two-dimensional spatial representation of the instructed task dimensions. In Experiment 1, distances spanning the task space in two dimensions explained behaviour better than those spanning either just a single, most relevant task-score, or other simpler single-dimensional heuristics. Thus, participants kept the full spatial relational structure between words, rather than the most compressed version of what the task required. With practice, distances in the task space also became more influential on the time it took participants to make their decisions. These results are in line with the cognitive map accounts,^2,3,9^ and with neuroimaging findings showing representations of task-relevant spaces.^13,14^ Importantly, our findings extend the cognitive map literature from newly learning spaces to how familiar concepts are recruited for reasoning, showing that map-like representations may generalize to real-world concepts.^3,9^

This task-relevant map did not, however, fully explain the observed behaviour. Participants’ decision times were also shaped by distances in the semantic space, and rich knowledge acquired over a lifetime that was not relevant to the task. This influence was best captured by a coarser depiction of the semantic space, based on the object membership to semantic categories, rather than distance between individual words. Furthermore, this category structure influenced how the task map was used, with task-space distance having the strongest influence on decisions when items came from close, or same, categories. Category membership is a salient property of objects that is activated automatically and rapidly.^29^ On this view, categories may be obligatorily activated and enter judgments, even when this knowledge does not help. An alternative explanation of the observed findings may be that the category centroids provide a less noisy estimate of similarity than the item-level distances. This may be particularly applicable to our design since we used obtained normative ratings rather than participants’ own ratings, and objects’ semantic representations may diverge more at the level of single words than broader categories. Either way, participants’ decisions were clearly shaped by high-dimensional conceptual space beyond what the task required from them.

These results have important implications for cognitive map theories. Those theories propose that reasoning operates by navigating task-relevant low-dimensional maps, which offers both flexibility and generalizability, whereas irrelevant dimensions do not take a role in this process.^3,9^ This claim has, however, not been tested to date since paradigms typically involve learning of new task spaces from scratch where no other existent knowledge can interfere. In our task, where participants were tasked to reason on a task space from world knowledge they already had, we did not observe that irrelevant dimensions were completely shut down. Instead, semantic distance between concepts still influenced the decisions. Thus, both task-relevant low-dimensional spaces and task-irrelevant intrinsic high-dimensional knowledge spaces shape reasoning processes. The next big open question is how these spaces may interact. There are at least three possibilities we entertain.

First, the two spaces could operate separately, in different representational formats, and possibly even distinct brain regions. Task-relevant spatial representations, such as the map-like structure observed in Experiment 1, may be constructed in the hippocampal-entorhinal system.^2,10,30,31^ This would predict grid-like coding to be observed in the entorhinal cortex for a task as in Experiment 1, with task-dimensions shaped into a map, over which hexagonal symmetric coding should be observed.^8,10^ Semantic representations, by contrast, may be accessed from the anterior temporal lobe.^17,32^ This would particularly fit the category-level nature of the semantic effect we observed, as the anterior temporal lobe has been most linked to taxonomic type of semantic knowledge (i.e. category membership).^33^ Another possibility is that semantic structure itself may be represented within a different part of hippocampus, in line with findings that both semantic and newly learned relational structure can been found within separate populations of the hippocampus,^34^ as well as reports on concept-cells in medial temporal lobe.^35,36^ The task-relevant low-dimensional and knowledge-based high-dimensional spaces may get combined closer to the decision output process, in prefrontal regions that represent task goals and bias processing towards task-relevant information,^37,38^ which is where the interaction between the two spaces we observed could arise.

A second possibility is that there is only a single task map that is being operated on, which is an imperfect readout from semantic space. This would result in a somewhat warped two-dimensional (in Experiment 1) or one-dimensional (in Experiment 2) space onto which other semantic dimensions leak. However, the time course of the two contributions speaks against a single leaky space. If semantic influence were just a by-product of an imperfect projection, it should change together with the task space with trialwise feedback. Instead, we observed the contribution of task-relevant dimensions increasing over the course of an experiment, while semantic contributions remained stable throughout.

The third possibility is that the task map emerges within semantic space itself, by enhancing task-relevant dimensions and attenuating, but not fully removing, the influence of task-irrelevant dimensions. This resembles how attention operates more generally, with unattended information being attenuated rather than fully blocked.^39,40^ Attending to specific semantic domains similarly has been found to reshape cortical representations, with cortical regions expanding their tuning for the attended categories so that they are more discriminable, at the expense (but not full removal) of tuning to other categories.^41,42^ On this view, task-relevant top-down signals may act directly on semantic representations in semantic and prefrontal networks. Research on neural geometries further supports the view that high-dimensional representations are both very common and useful formats in the brain, as they allow many different readouts from the same population.^43–45^ Reasoning may therefore operate directly on the high-dimensional neural population code, with the observed task space in our experiments reflecting a simple linear readout of relevant dimensions in these regions, rather than a separate low-dimensional map that is constructed in the medial temporal lobe and then navigated for reasoning. Amongst the three possibility, we consider this third one to be most parsimonious with our data. It explains why task-relevant dimensions strengthen over time, while semantic influence persists continuously, as well as why the two may interact, since they both operate on the same underlying representation.

A separate open question relates to whether the observed one- and two-dimensional spaces of our two experiments rely on the same brain regions. Cognitive map research has usually focused on two-dimensional task spaces in medial temporal lobe and ventromedial prefrontal cortex, in line with the analogy of spatial grid- and place coding in two dimensions.^5,8,10,13,14^ In contrast, one-dimensional comparisons are usually linked to magnitude codes in the posterior parietal cortex, which are proposed to place different quantities on a common mental line that can generalize across contexts.^46–48^ Where, then, would we expect to observe the task spaces of Experiment 1 and 2? It seems unlikely that the neural ‘seat’ of computation would move between medial temporal lobe and parietal cortex depending on the dimensionality of task. Moreover, it seems very likely that we are able to reason in higher dimensions, over three or four dimensions at once. This seems difficult to reconcile with the findings that entorhinal cortex codes primarily for two spatial dimensions in terrestrial animals.^49–51^ Thus, how such structures may support reasoning over the many dimensions of conceptual knowledge remains an open question for future work.

There are several limitations of our study that should be acknowledged. First, task-space positions along size- and value-dimensions were based on obtained ratings,^23^ and semantic distances on word co-occurrence embeddings,^26^ neither of which may match exactly an individual participant’s representation. Second, the concept of value is arguably more subjective than that of size. Consistent with this, accuracy in Experiment 2 was lower for value than size judgments, and, across both experiments, the value distance effects increased over experimental blocks, suggesting participants adjusted their own estimates in response to provided feedback. Such possible mismatches between normative and individual representations likely add unsystematic noise and should, if anything, weaken the effects that we report. Having individualized measures would therefore likely reveal stronger effects of both task-relevant and semantic contributions to reasoning. Finally, in both experiments we explicitly instructed which dimensions to compare. In everyday life, by contrast, we first have to select which dimensions are the relevant ones, and how we do so is a core question for constructing cognitive maps.^52^ Moreover, whether low-dimensional maps emerge in more open-ended tasks (for instance, having to decide what to pack in a backpack for a weekend trip), remains an open question. Addressing this is challenging, since it is difficult to access which dimensions individuals use in open-ended tasks. Still, addressing this would be essential to understand whether everyday decisions involve constructing low-dimensional task maps at all.^3,9^

In summary, our findings extend the cognitive map theory to high-dimensional intrinsic knowledge, showing that we can form map-like spatial structures on demand from concepts we already know. Importantly, this task-relevant map does not fully account for the observed behaviour. Instead, high-dimensional semantic knowledge, even when irrelevant, continues to shape our decisions and influences how task-relevant knowledge is used. This suggests that flexible reasoning over everyday concepts may be better understood by emphasizing task-relevant dimensions within a rich conceptual space rather than constructing and navigating separate low-dimensional maps.

## Methods

### Preregistration

Both experiments were preregistered on Open Science Framework, Experiment 1: https://doi.org/10.17605/OSF.IO/9HYF8, and Experiment 2: https://doi.org/10.17605/OSF.IO/YF39E.

## Data and Code Availability

All data and code related to the current manuscript will be made openly available (upon user registration) on a Radboud Data Repository Site upon article acceptance, and to reviewers via a separate access link during the review process.

## Participants

A total of 122 subjects participated across the two experiments. Sixty-two subjects (40 female) between age 18 and 37 years participated in Experiment 1 (mean age = 23.5 years), and 60 subjects (50 female) between age 18 and 35 participated in Experiment 2 (mean age = 21.7 years).

None of the participants had past or current psychiatric or neurological disorders or dyslexia. Since the study was conducted in English, participants were required to have a good proficiency level of English. All participants gave written informed consent and received either monetary compensation (15€ per hour; amounting to 20€ in Experiment 1 and 15€ in Experiment 2), or student credits (1.0 credit per hour; 1.5 credit in Experiment 1 and 1.0 credit in Experiment 2). All participants took part in either Experiment 1 or 2, and no participant performed in both studies. The study was approved by the ethics committee of the Radboud University, Nijmegen (Experiment 1: ECSW-LT-2026-4-1-51531; Experiment 2: ECSW-LT-2026-6-22-76389).

A total of nine subjects were excluded from the two studies: six from Experiment 1 and three from Experiment 2. One subject from Experiment 1 was excluded because the computer crashed in the middle of the experiment deeming data unusable. The other eight participants across the two experiments were excluded because their accuracy was lower than two standard deviations below the group mean, in line with preregistered criterion for exclusion. All of these subjects had also a very fast mean reaction time and low variance, suggesting they did not attempt to perform the task as instructed.

## Experimental Design

### Stimuli

Words used in the experiment were concrete nouns for simple everyday objects and animals taken from the THINGSplus database.^23^ THINGSplus provides 1854 object nouns with ratings on a number of object properties. We chose value and size as the two features of interest, as they are largely unrelated features that can be applied to a large range of objects (in comparison to some other features such as naturalness or speed which are more binary in nature when applied to animate vs. inanimate objects). Ratings of size were originally obtained by participants locate an object’s size within a scale of other objects (e.g., “where is the size from ‘grain of sand’ over ‘microwave’ to ‘ambulance’”). They then had to indicate the possible range on which the object’s size can occur, using a scale of other objects. The value property was evaluated by having individuals rate the preciousness of every item on a seven-point Likert scale.^23^

From the THINGSplus dataset, words were further subselected. First, object nouns that can have multiple meanings were removed (e.g. ‘bank’). Second, words with high variance in provided ratings of size or value were filtered out (above the 95^th^ percentile of standard deviation for that property). Then, the two variables of *value* and *size* were scaled to a [0, 1] range. Furthermore, to include only words that are easily comprehensible, we excluded words with very low word frequency (<2 x 10^-6^ in the wordfreq Python library). Words for which no semantic embedding was provided (see below) were also removed. Finally, a manual check was performed excluding words that were deemed too difficult to understand for non-native English speakers (e.g. valve, cloak), as well words which did not comply with the cover story of Experiment 1 (see below; e.g. ear, chin, boy, baby).

This resulted in 428 concrete nouns that were used for both experiments. For each participant, 28 words were randomly selected for practice trials, leaving 400 words for the main part of each of the two experiments. See **Supplementary Table 3** for the whole list of words and their respective size and value ratings.

### Task design

Participants performed the studies in-person at the Donders Centre for Cognitive Neuroimaging. They performed the experiment in a behavioural cubicle, on a Windows computer with experiment implemented in MATLAB (R2024a) using Psychtoolbox (Version 3.0.11).

The trial structure was the same across both experiments. In every trial, participants first saw a fixation dot for 500 ms, followed by two object words that were presented simultaneously left and right of the previously shown fixation dot (see **Fig. 1a**). Participants always had to choose one of the two object words based on an instructed rule (see below). The words were presented until they responded or until the maximum of 8 seconds. Afterwards, participants received feedback with fixation turning green for correct responses, red for incorrect responses and blue in case they did not respond within the 8 s time window. Participants were rarely too late (less than 1 trial per experiment per participant), and these trials were excluded from later analyses. Responses were made through finger presses with the right index and middle finger on an external button box. Reaction times and response accuracy were recorded as dependent variables. The main experiment consisted of 800 trials, with each of the 400 words presented four times. The experiment was split into 16 blocks, each containing 50 trials. After every block, participants received overall feedback on their performance.

In Experiment 1, participants were instructed to perform a task introduced via a cover story. They were told that they are housekeepers for a rich family which is relocating overseas with a ship and trying to bring with them as many of their valuable items as they can given the limited ship cargo space. Since the family had already left, their task as a housekeeper was to choose which items will be sent after the family overseas. They were instructed to pick the item that is more valuable relative to each size between the pair of words in every trial. Participants were advised to apply their knowledge and intuition of the objects to judge their value and size as well as to apply the rule objectively. The correct choice in every trial was the object with the higher *bringability score*, defined as follows:

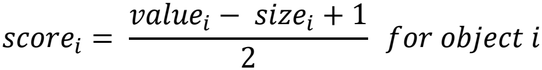

Participants were instructed that the feedback corresponded to the decision of the family and therefore might not always agree with their own. Trialwise feedback was aimed to help participants apply the instructed rule and to gradually shift their individual representations towards the task space.

In Experiment 2, there was no cover story, and participants were instead explicitly instructed to judge the two words based on either their size or value. In other words, on a given trial participants had to pick the word that was bigger or more valuable. The experiment was split into two halves, and whether participants started with the ‘size or ‘value’ judgment was counterbalanced across participants. They also received trialwise feedback, based on whether their choice corresponded to the which of the two items was higher on the used normative ratings.

Across both experiments, participants answered debriefing questions after the main part of the experiment, querying about their response strategy, and familiarity with the words encountered. In Experiment 1, participants additionally performed a spatial arrangement task,^53^ arranging a total of 30 words depending on their perceived size and value. The results of this task are not reported in the manuscript.

## Analysis Procedure

### Low-dimensional distance metrics

#### Experiment 1

To test which low-dimensional metric of task space best captured participants’ response times, we computed several distance predictors from the normalized size (S) and value (V) ratings of the two words presented in each trial (**Fig. 3a**; see **Table 1** below). The *2D distance* is the Euclidean distance between the two words in the task space. The Euclidean distance was chosen as the metric because both task dimensions are expressed on a common, interpretable scale and the word’s position along each dimension is task-relevant; thus Euclidean distance captures how far apart two words are in the task space that participants need to reason on. The *Size* and *Value distances* alone are the absolute differences on each dimension separately. The *max 1D distance* is the larger of the two differences (size or value) per each trial, as predicted if participants compared the words based on the dimension that separates them more. The bringability *score* of each word (v – s + 1)/2, is its position along the task-relevant axis that determines how ‘bringable’ each item is. The *score distance* is then respectively the absolute difference in score between the two words in a trial. The *orthogonal distance* is the absolute difference along the perpendicular axis, (v + s)/2, which captures how much the two words differ in overall magnitude (e.g. both large and valuable vs. both small and not valuable). Two words can be far apart on the orthogonal axis while having identical scores; in other words, this orthogonal distance is irrelevant to the decision. Score and orthogonal distance together span the same space as size and value, just rotated by 45° relative to the original axes of value and size. Finally, the *boundary distance* captures how close the words lie to the edges of task space. For each word, its boundary distance was computed to the nearest edge of the space, min (v, 1-v, s, 1-s), and the minimum value between the two words in a trial was taken as the distance per trial.

#### Experiment 2

In Experiment 2, participants judged the words on a single dimension only (size or value). The task-relevant low-dimensional predictor was therefore the *1D distance*: the absolute difference in size ratings between the two words on size trials, and the absolute difference in ratings on item value for the trials determining the larger value between the two items.

### High-dimensional distance metrics

The same high-dimensional predictors were used for both experiments (see **Table 1** below). To quantify semantic similarity between words, synset word embeddings were used,^54^ which quantify each word as a 300-dimensional vector.^26^ These embeddings are learnt from the distribution of word co-occurrence across large text corpora, such that words that occur in similar contexts are positioned in similar positions in the 300-dimensional embedding space. Therefore, the proximity of two vectors serves as a proxy for the semantic similarity between the two words.^19^ The *HD distance* is the cosine distance between the 300-dimensional embeddings of the two words (1 – cos(w_1_, w_2_)). Cosine distance is the standard similarity measure for word embeddings, because the vectors’ direction rather than length reflects a word meaning;^28^ thereby a cosine distance reflects the similarity between the meaning of two words.

The coarser high-dimensional distance, on the level of distance between semantic categories, was obtained by first clustering the 300-dimensional embeddings with Wards’ agglomerative hierarchical clustering. The resultant dendogram was cut at a cophenetic distance of *t* = 55, yielding eight clusters (see **Fig. 4**, **Supplementary Table 3**). The clusters were labelled by hand as (1) vehicles, (2) clothes & accessories, (3) instruments & technology, (4) manipulable items, (5) indoor items, (6) plants & plant food, (7) animals & animal products, and (8) processed food. For each of the eight categories, its centroid was computed as the mean of the embeddings of its member words. The *category distance* is therefore the cosine distance between the centroids of the categories of the two words, and is 0 for words within the same category. The clustering of semantic categories was quantified with the silhouette coefficient (using the Euclidean distance in task space, and cosine distance in the high-dimensional original space). The significance of the silhouette coefficient was tested against 5,000 random permutations of category labels across words to obtain a null distribution of silhouette coefficients.

### Linear Mixed Effects Modelling

Response times (RTs) were the main dependent variable. Response accuracy served as a means to control participants’ compliance with the task and to maintain motivation during the course of the experiment. Because correctness in this design is inherently subjective, accuracy was not analyzed further, and both correct and incorrect trials were included in linear mixed-effects modelling analyses. Trials without a response within the 8-s window were excluded.

RTs were log-transformed and analyzed with linear mixed-effects models using the lme4 package^55^ in R (version 4.5.1), with p-values for fixed effects based on Satterthwaite-approximated degrees of freedom (lmerTest^56^). The models shared the same baseline, separately for Experiment 1 and 2. Across both experiments, the baseline included experimental block, to account for effects of time on task such as learning, and word repetitions, and word frequency and word length of each of the two words, to account for differences in reading time due to word lexical properties. Word frequency was quantified as zipf values based on the SUBTLEX-UK corpus,^57^ and word length as the number of letters per word.

Additionally, all models included random intercepts for participants, to capture individual differences in overall response speed, and separate random intercepts for the first and second word, to capture word-specific effects that were not explained by word frequency or length. In addition, we included by-participant random slopes for block to capture differences in learning across blocks between participants, and for each distance predictor in the model, to account for individual differences in the strengths of distance effects. In Experiment 2, we additionally included a random slope of participants by judged dimension (value or size). The main reason for including a random slope of participants by each distance effect was to ensure that the distance effects were estimated independently for each participant, thus allowing us to infer that the distance effects generalize across population.^58,59^ We chose to not include all possible random slopes, since overly complex models lose statistical power.^59,60^ For this reason we did not include random slopes for interactions or by-word random slopes.

All continuous predictors were z-scored across trials before model fitting.

#### Experiment 1

The baseline model was:

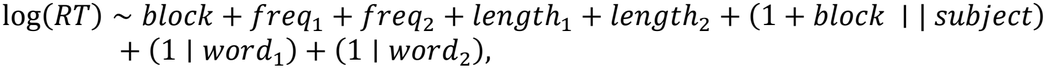

where 1 and 2 relate to the first and second word per trial. Each main model added the distance predictors (**Table 1**), together with block and their two-way interactions:

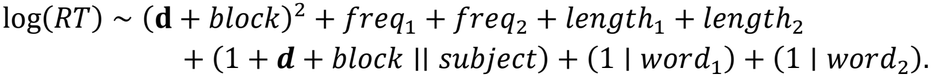

Each model estimated the main effect of each distance, the interaction with block (whether the effect of distance on RT changed over the experimental blocks), and, in model with more than one distance, the interaction between the distance metrics.

#### Experiment 2

Participants compared the two words in one half of the experiment on size and in the other on value. The baseline model therefore additionally included the judged dimension (size = -0.5, value = +0.5), and interaction with the block to account for overall differences in RTs for the judgments between the two dimensions, and the change in RTs between dimensions over the experimental blocks. The baseline model was:

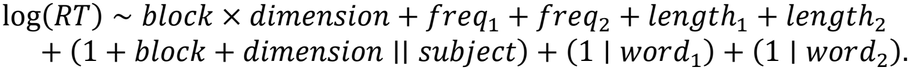

The main models included 1D or HD distances (HD or category) as distance predictor *d* and interaction with block and dimension, as well as interactions between distance metrics in the combination 1D + HD, or 1D + category models.

All distance predictors were z-scored across trials before being entered as fixed effects in the mixed-effects models.

#### Model comparison

All models were fit with maximum likelihood and compared using the Akaike and Bayesian information criteria (AIC, BIC), reported as differences (ΔAIC, ΔBIC) from the best-fitting model in any given comparison. We used AIC as the primary criterion, as preregistered for Experiment 2, and applied the same to Experiment 1. There were two reasons why we chose AIC as the primary criterion. First, all of our candidate models are approximations by constructions since the distance predictors are derived from normative ratings^23^ and corpus-based embeddings^26^ rather than participant’s own representations, and AIC is known to select the model that best approximates the data generating process, whereas BIC assumes the true model is among the candidates.^61,62^ Additionally, BIC’s penalty depends on sample size, which is ill-defined for trial-level data nested within participants and for N defined by trials across participants becomes overly penalizing.^63^ The best-fitting model was the same under both AIC and BIC criteria in all main model comparisons across Experiments 1 and 2 (**Supplementary Table 1** and **Supplementary Table 2**).

For nested models, we additionally tested whether the added predictors improved the model fit using the likelihood-ratio tests (χ² test, with degrees of freedom being the number of added parameters spanning both fixed effects and the random slope of participants by added distance). Parameter estimates were obtained from fits by restricted maximum likelihood (REML).

#### Statistical comparison

All of the reported pairwise t-tests have probability values associated with two-sided tests.

## Acknowledgements

This publication is part of the NWO Talent Programme Veni fellowship awarded to EB [VI.Veni.231G.048] financed by the Dutch Research Council (NWO) under the grant [https://doi.org/10.61686/SDJVR33307]. The funders had no role in study design, data collection and analysis, decision to publish or preparation of the manuscript.

