## Supplementary information for "Low-dimensional reasoning uses high-dimensional knowledge"

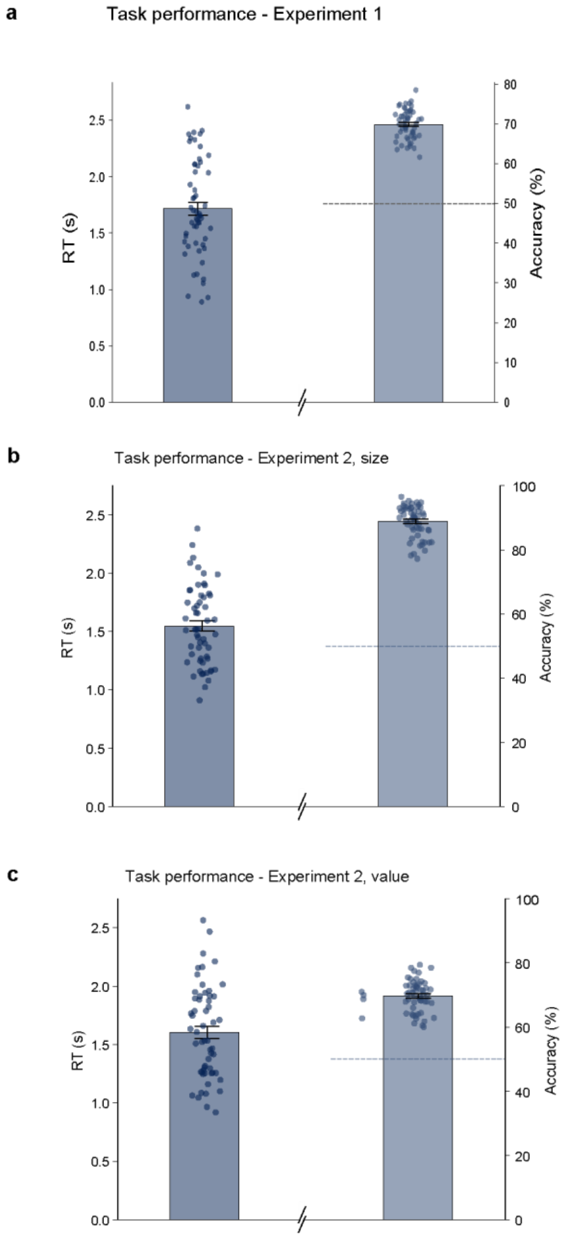


**Supplementary Figure 1. Behavioural performance in terms of reaction times (RTs) and accuracy across experiments. a,** Task performance (N=56) in Experiment 1 in terms of response times (RT; in seconds) and accuracy (percentage of correct trials). Individual participants’ RTs and accuracy are shown as individual dots. Bars show the group mean, and error bars reflect the standard error of the mean. The dashed line for accuracy indicates chance-level performance (50%). **b, c,** Task performance in Experiment 2 (N=57), in terms of RTs (in seconds) and accuracy (in percentage correct) for ‘size’ **(b)** and ‘value’ **(c)** comparisons.

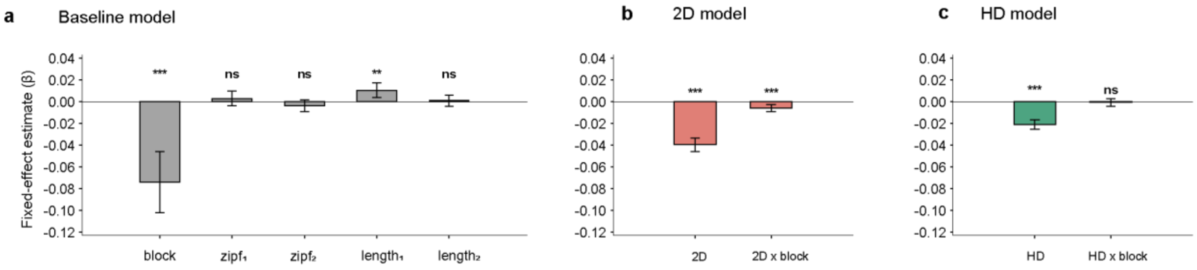


**Supplementary Figure 2. Fixed effect estimates of the baseline, 2D and HD models for Experiment 1 predicting the log-transformed reaction times (RTs). a,** The baseline model. Participants became faster over the course of the experiment (significant effect of block). Furthermore, longer first words slowed their responses. Neither the word frequency nor the length of the second word affected their RTs. **b,** In the 2D model, both the 2D parameter influenced RTs (participants being faster with bigger distance), and this effect grew stronger across blocks. **c,** In the HD model, the HD parameter influenced RTs, also with participants responding faster to pairs of words with bigger HD distance, but this effect did not change across blocks. Error bars reflect 95% confidence intervals. *** denotes $P < 0.001$, ** denotes $P < 0.01$, and ns denotes not significant ($P > 0.05$).

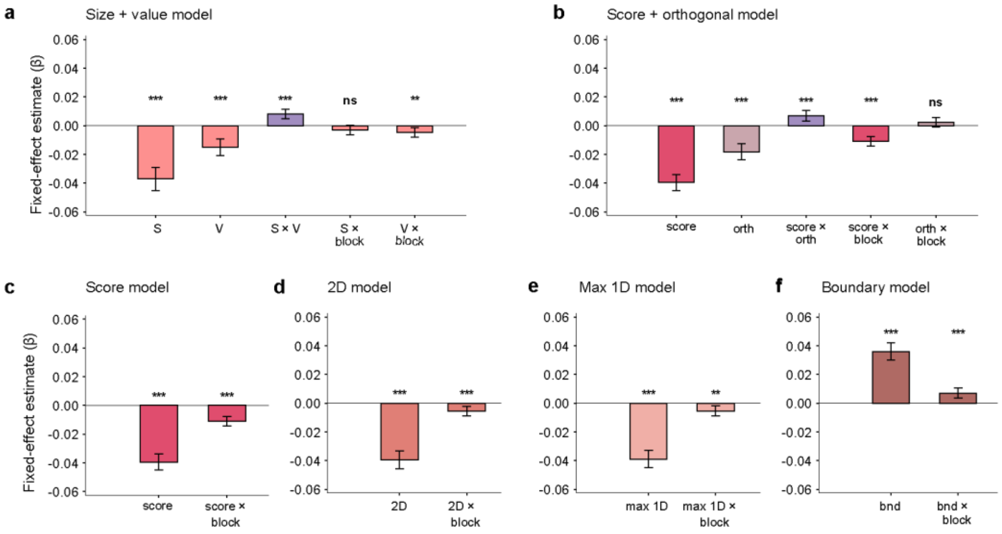


**Supplementary Figure 3. Fixed effect estimates for the low-dimensional models for Experiment 1.** **a,** Size (S) and value (V) model. **b,** Score and orthogonal model. **c,** Score model. **d,** 2D model. **e,** Maximum 1D model. **f,** Boundary model. Error bars reflect 95% confidence intervals. *** denotes $P < 0.001$, ** denotes $P < 0.01$ and ns denotes not significant ($P > 0.05$).

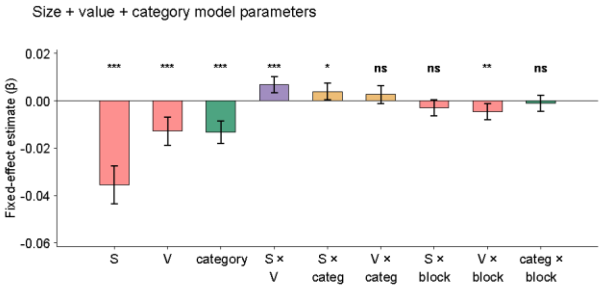


**Supplementary Figure 4. Fixed effect estimates for the winning model explaining reaction times in Experiment 1: size + value + category model.** All three distances uniquely contributed to explaining reaction times, with word pairs that were further apart in terms of size, value or category distance being responded to faster. Furthermore, size and value interacted, and so did size and category, but not value and category. Amongst the three distances, only the influence of value distance changed significantly across blocks (becoming stronger). Error bars reflect 95% confidence intervals. *** denotes $P < 0.001$, ** denotes $P < 0.01$, * denotes $P < 0.05$, and ns denotes not significant ($P > 0.05$).

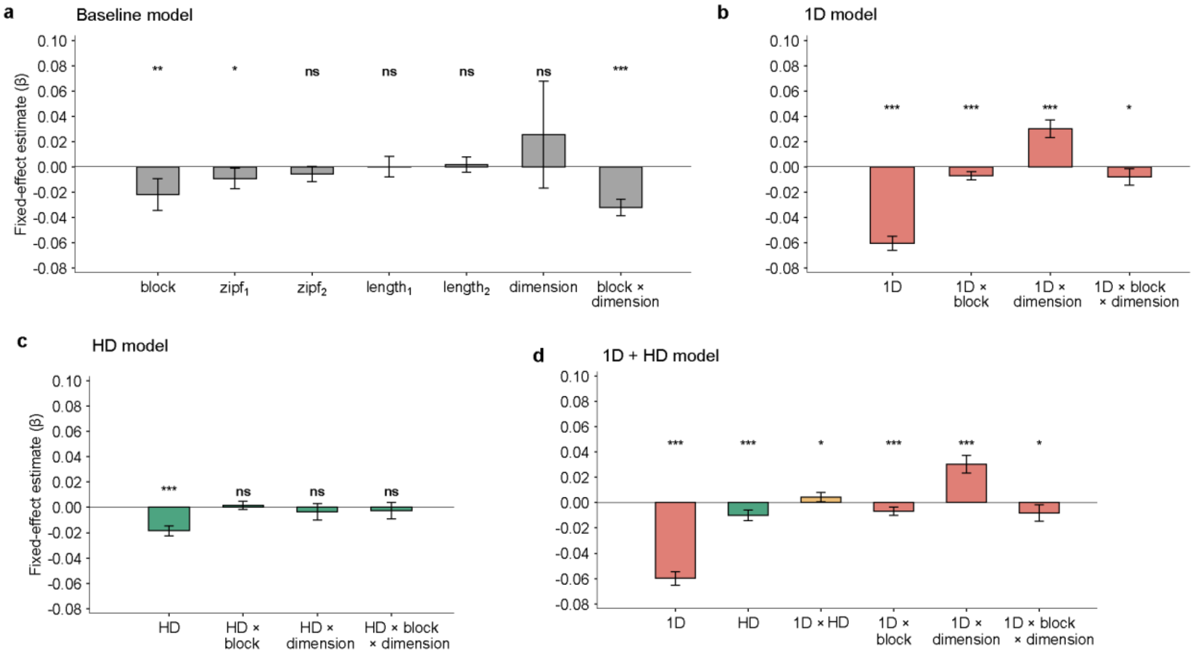


**Supplementary Figure 5. Fixed effect estimates for the baseline, 1D, HD and 1D+HD model for Experiment 2. a,** The baseline model. Participants became faster over the course of the experiment (significant effect of block). Furthermore, the more frequent the first word ($zipf_1$), the faster the responses. Neither the word frequency of the second word neither the length of either word influenced reaction times. Reaction times did not differ significantly between ‘size’ and ‘value’ judgments. The dimension interacted with block number, with participants becoming increasingly fast over time, more for the value than size judgments. **b,** The 1D model, showing a significant effect of 1D (the bigger the distance, the faster the responses), as well as interaction with block, such that this effect grows over time. The 1D effect also interacted with dimension, as well as with dimension and block. **c,** HD model showed a significant influence of HD distance on reaction times (the larger the distance, the faster the responses), but there was no interaction with either block, dimension, or combination of the two. **d,** The 1D+ H D model showing the contribution of the parameters in a joint model, to explain the response times. Error bars reflect 95% confidence intervals. *** denotes $P < 0.001$, ** denotes $P < 0.01$, * denotes $P < 0.05$ and ns denotes not significant ($P > 0.05$).

| Model | df | AIC | ΔAIC | BIC | ΔBIC | logLik |
| --- | --- | --- | --- | --- | --- | --- |
| **Size + value + category** | **23** | **36501.83** | **0.00** | **36702.14** | **0.00** | **-18227.92** |
| Size + value + HD | 23 | 36530.92 | 29.09 | 36731.22 | 29.09 | -18242.46 |
| Score + orthogonal + category | 23 | 36537.61 | 35.77 | 36737.91 | 35.77 | -18245.80 |
| Size + value | 18 | 36562.21 | 60.37 | 36718.97 | 16.83 | -18263.10 |
| Score + orthogonal + HD | 23 | 36566.18 | 64.34 | 36766.48 | 64.34 | -18260.09 |
| Score + orthogonal | 18 | 36593.17 | 91.34 | 36749.93 | 47.79 | -18278.58 |
| 2D + category | 18 | 36663.04 | 161.21 | 36819.80 | 117.67 | -18313.52 |
| 2D + HD | 18 | 36686.15 | 184.32 | 36842.91 | 140.77 | -18325.08 |
| Score | 14 | 36721.24 | 219.41 | 36843.16 | 141.03 | -18346.62 |
| 2D | 14 | 36723.49 | 221.65 | 36845.41 | 143.27 | -18347.74 |
| Max 1D | 14 | 36738.21 | 236.38 | 36860.14 | 158.00 | -18355.11 |
| Boundary | 14 | 36903.54 | 401.70 | 37025.46 | 323.32 | -18437.77 |
| HD | 14 | 37039.66 | 537.83 | 37161.58 | 459.45 | -18505.83 |
| Baseline | 11 | 37159.47 | 657.64 | 37255.27 | 553.14 | -18568.74 |

ML fits (REML = FALSE). Sorted by AIC; Δ relative to the lowest value in the column. df = number of parameters (k).
Observations: 44749

**Supplementary Table 1.** Model comparisons for all models investigated using linear mixed-effects models in the analysis for Experiment 1. Δ values are differences from the best-fitting model. All models were fitted by maximum likelihood to make the information criteria comparable, and each included the nuisance predictors of the baseline model, and by-participant random slopes for each distance predictor. The best-fitting model by both criteria is printed in bold.

| **Model** | **df** | **AIC** | **ΔAIC** | **BIC** | **ΔBIC** | **logLik** |
|---|---:|---:|---:|---:|---:|---:|
| **1D + category** | **22** | **34230.42** | **0.00** | **34422.40** | **0.00** | **-17093.21** |
| 1D + HD | 22 | 34289.98 | 59.55 | 34481.95 | 59.55 | -17122.99 |
| 1D | 19 | 34328.79 | 98.37 | 34494.58 | 72.19 | -17145.39 |
| Category | 19 | 35356.86 | 1126.43 | 35522.65 | 1100.26 | -17659.43 |
| HD | 19 | 35424.67 | 1194.24 | 35590.46 | 1168.06 | -17693.33 |
| Baseline | 14 | 35520.83 | 1290.41 | 35643.00 | 1220.60 | -17746.42 |

ML fits (REML = FALSE). Sorted by AIC; Δ relative to the lowest value in the column. df = number of parameters (k).
Observations: 45528

**Supplementary Table 2. AIC and BIC scores for all models in Experiment 2.** Model comparison for all used linear mixed-effects models in the analysis for Experiment 2. Δ values are differences from the best-fitting model. All models were fitted by maximum likelihood to make the information criteria comparable, each included the nuisance predictors of the baseline model, and by-participant random slopes for each distance predictor. The best-fitting model by both criteria is printed in bold.

### Object words used in the experiment (N = 428)

| Word | Size | Value | Word | Size | Value |
| --- | --- | --- | --- | --- | --- |
| ***Animals & animal products (n = 82)*** | | | | | |
| alligator | 0.67 | 0.58 | lion | 0.67 | 0.82 |
| bear | 0.70 | 0.67 | lobster | 0.42 | 0.68 |
| beaver | 0.48 | 0.72 | monkey | 0.54 | 0.80 |
| bee | 0.10 | 0.84 | moose | 0.76 | 0.75 |
| boar | 0.61 | 0.46 | mosquito | 0.03 | 0.16 |
| bug | 0.10 | 0.48 | moth | 0.15 | 0.54 |
| bull | 0.74 | 0.65 | nest | 0.36 | 0.81 |
| butterfly | 0.19 | 0.90 | octopus | 0.50 | 0.71 |
| camel | 0.78 | 0.62 | otter | 0.50 | 0.75 |
| cat | 0.45 | 0.79 | owl | 0.44 | 0.87 |
| caterpillar | 0.16 | 0.63 | oyster | 0.23 | 0.55 |
| chick | 0.29 | 0.81 | panda | 0.65 | 0.90 |
| cobra | 0.46 | 0.41 | panther | 0.64 | 0.75 |
| cow | 0.73 | 0.70 | parrot | 0.41 | 0.86 |
| coyote | 0.58 | 0.54 | peacock | 0.55 | 0.85 |
| crab | 0.34 | 0.65 | penguin | 0.51 | 0.88 |
| crow | 0.41 | 0.58 | pig | 0.57 | 0.57 |
| deer | 0.66 | 0.81 | pigeon | 0.39 | 0.49 |
| dog | 0.53 | 0.90 | pony | 0.69 | 0.82 |
| dolphin | 0.70 | 0.91 | puppy | 0.43 | 0.99 |
| donkey | 0.67 | 0.68 | rabbit | 0.41 | 0.76 |
| duck | 0.44 | 0.78 | reindeer | 0.68 | 0.82 |
| eagle | 0.51 | 0.90 | rooster | 0.46 | 0.62 |
| egg | 0.24 | 0.58 | saddle | 0.52 | 0.50 |
| elephant | 0.88 | 0.92 | scorpion | 0.23 | 0.31 |
| feather | 0.24 | 0.54 | shark | 0.73 | 0.57 |
| fly | 0.07 | 0.24 | sheep | 0.61 | 0.75 |
| fox | 0.52 | 0.78 | shrimp | 0.19 | 0.49 |
| frog | 0.27 | 0.65 | ski | 0.56 | 0.38 |
| giraffe | 0.86 | 0.83 | slug | 0.16 | 0.30 |
| goat | 0.58 | 0.68 | snail | 0.16 | 0.65 |
| goose | 0.50 | 0.64 | squid | 0.47 | 0.50 |
| gorilla | 0.70 | 0.78 | squirrel | 0.38 | 0.68 |
| hamster | 0.30 | 0.79 | swan | 0.50 | 0.80 |
| hawk | 0.49 | 0.68 | tiger | 0.67 | 0.82 |
| honey | 0.22 | 0.77 | turkey | 0.50 | 0.61 |
| horse | 0.76 | 0.81 | wasp | 0.11 | 0.42 |
| kangaroo | 0.66 | 0.80 | whale | 0.95 | 0.86 |
| kitten | 0.39 | 0.86 | wolf | 0.60 | 0.69 |

| | | | | | |
|---|---|---|---|---|---|
| lamb | 0.58 | 0.84 | worm | 0.15 | 0.37 |
| leopard | 0.62 | 0.72 | zebra | 0.71 | 0.79 |
| ***Plants & plant foods (n = 56)*** | | | | | |
| almond | 0.12 | 0.57 | melon | 0.41 | 0.60 |
| apple | 0.30 | 0.50 | mint | 0.12 | 0.57 |
| avocado | 0.30 | 0.56 | mushroom | 0.22 | 0.51 |
| banana | 0.37 | 0.53 | nut | 0.13 | 0.49 |
| bean | 0.08 | 0.50 | olive | 0.13 | 0.49 |
| berry | 0.12 | 0.62 | onion | 0.31 | 0.37 |
| bouquet | 0.44 | 0.73 | orange | 0.31 | 0.62 |
| broccoli | 0.26 | 0.39 | orchid | 0.32 | 0.83 |
| bush | 0.54 | 0.51 | peach | 0.29 | 0.68 |
| cabbage | 0.40 | 0.52 | peanut | 0.12 | 0.37 |
| carrot | 0.29 | 0.46 | pear | 0.31 | 0.53 |
| celery | 0.34 | 0.51 | pineapple | 0.40 | 0.64 |
| cherry | 0.14 | 0.57 | plum | 0.26 | 0.61 |
| cinnamon | 0.11 | 0.56 | popcorn | 0.12 | 0.34 |
| coconut | 0.38 | 0.46 | potato | 0.30 | 0.46 |
| cucumber | 0.36 | 0.47 | pumpkin | 0.44 | 0.53 |
| daisy | 0.23 | 0.73 | raspberry | 0.12 | 0.66 |
| fig | 0.21 | 0.58 | rice | 0.03 | 0.64 |
| garlic | 0.18 | 0.50 | rose | 0.28 | 0.87 |
| ginger | 0.22 | 0.48 | salad | 0.37 | 0.40 |
| grain | 0.01 | 0.64 | seed | 0.04 | 0.64 |
| juice | 0.36 | 0.49 | soup | 0.32 | 0.49 |
| kiwi | 0.25 | 0.62 | spinach | 0.25 | 0.48 |
| lavender | 0.23 | 0.76 | strawberry | 0.19 | 0.66 |
| leaf | 0.24 | 0.52 | tomato | 0.28 | 0.60 |
| lemon | 0.27 | 0.54 | vase | 0.42 | 0.70 |
| lettuce | 0.39 | 0.46 | walnut | 0.17 | 0.52 |
| lime | 0.24 | 0.42 | watermelon | 0.45 | 0.46 |
| ***Processed food (n = 41)*** | | | | | |
| beer | 0.37 | 0.41 | milk | 0.38 | 0.56 |
| biscuit | 0.27 | 0.38 | muffin | 0.30 | 0.36 |
| bread | 0.41 | 0.59 | noodle | 0.20 | 0.46 |
| butter | 0.28 | 0.63 | oatmeal | 0.16 | 0.36 |
| cake | 0.44 | 0.67 | pancake | 0.37 | 0.47 |
| candy | 0.16 | 0.46 | pasta | 0.22 | 0.41 |
| champagne | 0.39 | 0.57 | pastry | 0.33 | 0.56 |
| cheese | 0.29 | 0.65 | pickle | 0.29 | 0.43 |
| chili | 0.26 | 0.33 | pie | 0.40 | 0.55 |
| chocolate | 0.22 | 0.61 | pizza | 0.45 | 0.51 |
| cocktail | 0.33 | 0.41 | pudding | 0.27 | 0.38 |
| cookie | 0.28 | 0.42 | sausage | 0.32 | 0.36 |

| | | | | | |
|---|---|---|---|---|---|
| cracker | 0.22 | 0.31 | spaghetti | 0.31 | 0.34 |
| cupcake | 0.28 | 0.47 | steak | 0.37 | 0.49 |
| donut | 0.32 | 0.41 | sushi | 0.22 | 0.49 |
| espresso | 0.28 | 0.46 | taco | 0.33 | 0.57 |
| grape | 0.15 | 0.62 | toast | 0.33 | 0.38 |
| hamburger | 0.34 | 0.40 | waffle | 0.32 | 0.49 |
| jam | 0.32 | 0.54 | wine | 0.41 | 0.61 |
| ketchup | 0.33 | 0.38 | yogurt | 0.28 | 0.39 |
| lemonade | 0.33 | 0.62 | | | |
| ***Clothes & accessories (n = 34)*** | | | | | |
| armor | 0.58 | 0.59 | pants | 0.53 | 0.44 |
| bikini | 0.42 | 0.45 | robe | 0.53 | 0.36 |
| blouse | 0.50 | 0.46 | scarf | 0.44 | 0.45 |
| boot | 0.43 | 0.41 | shirt | 0.50 | 0.47 |
| bra | 0.40 | 0.40 | shoe | 0.38 | 0.55 |
| coat | 0.55 | 0.45 | shorts | 0.45 | 0.27 |
| costume | 0.56 | 0.50 | skirt | 0.49 | 0.47 |
| curtain | 0.64 | 0.34 | sling | 0.45 | 0.40 |
| cushion | 0.50 | 0.35 | sock | 0.35 | 0.43 |
| dress | 0.56 | 0.54 | suit | 0.58 | 0.59 |
| flip-flop | 0.38 | 0.20 | sunglasses | 0.34 | 0.42 |
| goggles | 0.34 | 0.26 | sweater | 0.50 | 0.53 |
| helmet | 0.44 | 0.48 | umbrella | 0.51 | 0.42 |
| jacket | 0.53 | 0.53 | uniform | 0.55 | 0.61 |
| jeans | 0.53 | 0.46 | veil | 0.46 | 0.80 |
| pajamas | 0.53 | 0.31 | vest | 0.50 | 0.31 |
| panties | 0.40 | 0.49 | wig | 0.41 | 0.36 |
| ***Indoor items (n = 91)*** | | | | | |
| backpack | 0.48 | 0.39 | lantern | 0.43 | 0.50 |
| basket | 0.47 | 0.42 | lid | 0.38 | 0.19 |
| bathtub | 0.67 | 0.54 | lighter | 0.23 | 0.33 |
| bed | 0.72 | 0.61 | lipstick | 0.23 | 0.45 |
| belt | 0.43 | 0.34 | locker | 0.58 | 0.30 |
| bench | 0.65 | 0.48 | mailbox | 0.49 | 0.30 |
| bin | 0.53 | 0.20 | mascara | 0.22 | 0.39 |
| binder | 0.44 | 0.28 | mat | 0.51 | 0.24 |
| blanket | 0.61 | 0.66 | mattress | 0.72 | 0.43 |
| bottle | 0.38 | 0.44 | microwave | 0.50 | 0.29 |
| bowl | 0.38 | 0.41 | mug | 0.35 | 0.48 |
| brick | 0.40 | 0.34 | needle | 0.10 | 0.24 |
| brush | 0.35 | 0.38 | oven | 0.58 | 0.43 |
| bucket | 0.47 | 0.24 | pan | 0.44 | 0.39 |
| can | 0.34 | 0.20 | perfume | 0.28 | 0.65 |
| candle | 0.33 | 0.45 | pillow | 0.49 | 0.51 |

| | | | | | |
|---|---|---|---|---|---|
| canvas | 0.54 | 0.42 | plate | 0.40 | 0.53 |
| cap | 0.14 | 0.23 | pot | 0.43 | 0.32 |
| chair | 0.60 | 0.46 | puppet | 0.42 | 0.46 |
| chimney | 0.67 | 0.41 | purse | 0.43 | 0.66 |
| closet | 0.73 | 0.40 | racket | 0.47 | 0.28 |
| couch | 0.71 | 0.50 | radiator | 0.57 | 0.43 |
| counter | 0.60 | 0.39 | refrigerator | 0.67 | 0.49 |
| cream | 0.26 | 0.55 | shelf | 0.54 | 0.27 |
| cup | 0.32 | 0.28 | sink | 0.52 | 0.34 |
| desk | 0.64 | 0.47 | soap | 0.28 | 0.57 |
| door | 0.67 | 0.44 | sponge | 0.29 | 0.45 |
| drawer | 0.51 | 0.34 | spoon | 0.27 | 0.33 |
| drum | 0.51 | 0.50 | staple | 0.06 | 0.08 |
| dryer | 0.61 | 0.47 | sticker | 0.19 | 0.34 |
| dumpster | 0.74 | 0.09 | stool | 0.55 | 0.25 |
| envelope | 0.35 | 0.39 | suitcase | 0.54 | 0.38 |
| flashlight | 0.38 | 0.43 | swing | 0.62 | 0.32 |
| folder | 0.41 | 0.27 | table | 0.65 | 0.38 |
| fork | 0.30 | 0.37 | tent | 0.71 | 0.54 |
| freezer | 0.63 | 0.41 | thorn | 0.08 | 0.26 |
| gate | 0.71 | 0.37 | toaster | 0.46 | 0.36 |
| glove | 0.36 | 0.27 | toothbrush | 0.30 | 0.40 |
| glue | 0.28 | 0.20 | torch | 0.44 | 0.44 |
| gong | 0.57 | 0.56 | treadmill | 0.68 | 0.35 |
| gum | 0.13 | 0.25 | trunk | 0.55 | 0.51 |
| heater | 0.54 | 0.47 | vacuum | 0.57 | 0.29 |
| hose | 0.55 | 0.27 | wallet | 0.32 | 0.52 |
| jar | 0.36 | 0.52 | wax | 0.17 | 0.41 |
| kettle | 0.43 | 0.40 | whistle | 0.18 | 0.28 |
| lamp | 0.49 | 0.53 | | | |
| ***Manipulable objects (n = 69)*** | | | | | |
| altar | 0.64 | 0.72 | knob | 0.27 | 0.48 |
| arrow | 0.43 | 0.39 | knot | 0.17 | 0.42 |
| axe | 0.49 | 0.38 | ladder | 0.73 | 0.28 |
| barrel | 0.59 | 0.35 | leash | 0.44 | 0.31 |
| baseball | 0.30 | 0.36 | lego | 0.14 | 0.34 |
| basketball | 0.44 | 0.30 | map | 0.51 | 0.63 |
| book | 0.40 | 0.80 | marker | 0.27 | 0.30 |
| broom | 0.53 | 0.31 | medal | 0.25 | 0.85 |
| bullet | 0.13 | 0.30 | necklace | 0.25 | 0.79 |
| calculator | 0.34 | 0.38 | notebook | 0.42 | 0.39 |
| cannon | 0.69 | 0.45 | pearl | 0.09 | 0.97 |
| card | 0.27 | 0.30 | pen | 0.27 | 0.38 |
| chain | 0.33 | 0.16 | pencil | 0.29 | 0.32 |

| | | | | | |
|---|---|---|---|---|---|
| chalk | 0.19 | 0.36 | pin | 0.12 | 0.27 |
| chips | 0.23 | 0.35 | razor | 0.26 | 0.32 |
| clock | 0.40 | 0.68 | revolver | 0.38 | 0.44 |
| coal | 0.23 | 0.49 | rifle | 0.54 | 0.41 |
| coin | 0.13 | 0.76 | ring | 0.13 | 0.92 |
| compass | 0.27 | 0.70 | ruler | 0.40 | 0.23 |
| crown | 0.39 | 0.93 | saw | 0.49 | 0.32 |
| diamond | 0.08 | 0.99 | scale | 0.50 | 0.37 |
| dice | 0.13 | 0.30 | scissors | 0.34 | 0.27 |
| doll | 0.41 | 0.65 | screw | 0.13 | 0.22 |
| drill | 0.42 | 0.44 | slide | 0.73 | 0.36 |
| dynamite | 0.37 | 0.39 | spear | 0.56 | 0.34 |
| football | 0.42 | 0.34 | stick | 0.40 | 0.28 |
| globe | 0.46 | 0.47 | sword | 0.54 | 0.54 |
| grenade | 0.31 | 0.21 | tape | 0.25 | 0.31 |
| gun | 0.42 | 0.32 | throne | 0.66 | 0.85 |
| hammer | 0.41 | 0.31 | trophy | 0.44 | 0.81 |
| handle | 0.32 | 0.28 | volleyball | 0.43 | 0.26 |
| ink | 0.12 | 0.46 | watch | 0.25 | 0.64 |
| jewel | 0.13 | 0.96 | wire | 0.17 | 0.36 |
| key | 0.19 | 0.49 | yo-yo | 0.27 | 0.30 |
| knife | 0.33 | 0.43 | | | |
| ***Instruments & technology (n = 27)*** | | | | | |
| cellphone | 0.33 | 0.60 | phone | 0.35 | 0.44 |
| charger | 0.28 | 0.41 | photograph | 0.36 | 0.92 |
| computer | 0.49 | 0.61 | piano | 0.70 | 0.80 |
| flute | 0.40 | 0.60 | plug | 0.21 | 0.36 |
| guitar | 0.55 | 0.63 | printer | 0.51 | 0.41 |
| harp | 0.63 | 0.82 | projector | 0.48 | 0.45 |
| headphones | 0.31 | 0.47 | radio | 0.45 | 0.47 |
| headset | 0.39 | 0.29 | scanner | 0.47 | 0.32 |
| keyboard | 0.46 | 0.65 | stereo | 0.51 | 0.51 |
| laptop | 0.47 | 0.69 | telescope | 0.57 | 0.64 |
| lens | 0.21 | 0.71 | trumpet | 0.49 | 0.70 |
| microphone | 0.36 | 0.33 | violin | 0.50 | 0.75 |
| microscope | 0.45 | 0.74 | webcam | 0.24 | 0.45 |
| mixer | 0.45 | 0.42 | | | |
| ***Vehicles (n = 28)*** | | | | | |
| airplane | 0.99 | 0.71 | motorcycle | 0.70 | 0.62 |
| ambulance | 0.88 | 0.67 | scooter | 0.61 | 0.38 |
| balloon | 0.42 | 0.36 | ship | 0.98 | 0.71 |
| bike | 0.64 | 0.45 | taxi | 0.83 | 0.41 |
| bus | 0.93 | 0.37 | tractor | 0.86 | 0.48 |
| canoe | 0.71 | 0.55 | trailer | 0.84 | 0.37 |

| | | | | | |
|---|---|---|---|---|---|
| car | 0.83 | 0.78 | train | 1.00 | 0.59 |
| carriage | 0.77 | 0.58 | trolley | 0.88 | 0.54 |
| cart | 0.61 | 0.39 | van | 0.86 | 0.41 |
| engine | 0.58 | 0.55 | wagon | 0.67 | 0.59 |
| ferry | 0.96 | 0.64 | wheel | 0.52 | 0.47 |
| helicopter | 0.93 | 0.54 | wheelchair | 0.60 | 0.65 |
| jeep | 0.82 | 0.56 | windshield | 0.60 | 0.53 |
| kite | 0.49 | 0.45 | yacht | 0.96 | 0.65 |

**Supplementary Table 3.** Complete set of object words used across both Experiment 1 and Experiment 2 ($N = 428$), with categories derived from hierarchical clustering algorithm. Names of categories were assigned by hand and do not necessarily correspond to all elements of a category. Size and Value correspond to the normalized ratings for size and value, respectively, both on a scale from 0 to 1, derived from the THINGSplus database.[23]
